# NET-Reactive Antibodies in Ulcerative Colitis Relate to Atypical ANCA, NET Clearance, and Disease Severity

**DOI:** 10.64898/2026.12.11.770607

**Authors:** Erick A. Mendieta-Escalante, Daniela Parada-Venegas, Caroline Roozendaal, Arno R. Bourgonje, Marcela A. Hermoso, Klaas Nico Faber, Gerard Dijkstra

**Author notes:** Corresponding author: **Correspondence:** Prof. Dr. Gerard Dijkstra, University Medical Center Groningen, Department of Gastroenterology and Hepatology, Antonius Deusinglaan 1, 9713 AV Groningen, The Netherlands. These authors contributed equally to this manuscript (Klaas Nico Faber, Gerard Dijkstra).

## Abstract

**Background and aims:** Ulcerative colitis (UC) is characterized by extensive neutrophil infiltration and neutrophil extracellular trap (NET) formation. Atypical anti-neutrophil cytoplasmic antibodies (a-ANCAs), detected in 50–80% of patients with UC, have incompletely defined antigenic targets, limiting their clinical utility. We investigated whether antibodies in UC sera recognize NET-associated structures and whether this reactivity is associated with altered NET clearance and disease severity.

**Methods:** Sera and colon biopsies from UC patients, Crohn’s disease patients, and healthy controls were analyzed. NETs were induced with PMA or LPS-activated platelets. Indirect immunofluorescence characterized antibody reactivity in a-ANCA-positive sera using ethanol-fixed neutrophils and NETs before/after DNase or trypsin treatment. IgG reactivity against NET structures was evaluated in 61 IBD patients. Macrophage-mediated NET clearance was assessed by immunofluorescence, and cytokine expression by qPCR.

**Results:** UC sera with high a-ANCA titers showed increased reactivity against paraformaldehyde-fixed NETs, which in most samples was lost after DNase or trypsin treatment, supporting dependence on NET-associated DNA and protein. We termed this reactivity anti-NET antibodies (ANETAs); its overlap with a-ANCA status was only partial. ANETA-positive sera bound platelet-induced NETs more strongly than PMA-induced NETs and stained NET-like structures in inflamed UC mucosa. NETs pretreated with ANETA-positive UC sera showed reduced macrophage-mediated clearance and increased macrophage pro-inflammatory gene expression in vitro. In the selected retrospective UC cohort, ANETA positivity was associated with an aggressive disease phenotype.

**Conclusions:** NET-reactive serum antibodies may identify an immunological phenotype in UC associated with altered macrophage-mediated NET handling and greater disease burden in this cohort. Further analytical validation and purified-antibody studies are required to establish clinical utility and antibody-specific causality.

## Introduction

Ulcerative colitis (UC) and Crohn’s disease (CD) are the principal forms of inflammatory bowel disease (IBD), characterized by chronic, relapsing inflammation of the gastrointestinal tract. In UC, inflammation primarily involves the colonic mucosa, whereas CD can cause discontinuous, transmural inflammation throughout the gastrointestinal tract. Both conditions arise from complex interactions among genetic susceptibility, immune dysregulation, environmental factors, and the intestinal microbiota[1].

Neutrophils are prominent components of active UC inflammation. Their accumulation in the colonic mucosa correlates with disease activity[2,3]. Neutrophil-derived calprotectin is widely used as a fecal biomarker of intestinal inflammation[4]. Neutrophils may also contribute to the autoimmune features of UC, as illustrated by the frequent detection of atypical anti-neutrophil cytoplasmic antibodies (a-ANCAs). These antibodies are reported in approximately 50%–80% of patients with UC and in a smaller proportion of patients with CD[5]. Unlike classical cytoplasmic and perinuclear ANCA patterns associated with antibodies against proteinase 3 (PR3) and myeloperoxidase (MPO), respectively[6], the antigenic determinants underlying a-ANCA reactivity in IBD remain incompletely defined[7].

The detection of a-ANCAs is strongly influenced by neutrophil fixation. Atypical staining is most readily visualized on ethanol-fixed neutrophils, whereas it may be absent or markedly reduced on paraformaldehyde-fixed cells[8]. Ethanol permeabilizes cellular membranes and redistributes cytoplasmic and nuclear components, potentially exposing composite epitopes that are not accessible in intact or cross-linked neutrophils. Previous studies suggest that some a-ANCA reactivity depends on interactions between neutrophil proteins and nuclear DNA[9]. Nevertheless, the molecular composition and biological relevance of these fixation-dependent antigenic structures remain uncertain[10].

Neutrophil extracellular traps (NETs) may provide a biologically relevant source of such DNA–protein structures. NETs consist of extracellular chromatin associated with histones, granular enzymes, and antimicrobial proteins, including MPO, neutrophil elastase, and lactoferrin[11,12]. NET composition varies according to the initiating stimulus and the cellular pathway through which extracellular chromatin is released. Some stimuli, such as phorbol myristate acetate (PMA), induce delayed NET release accompanied by loss of membrane integrity (lytic NETs), whereas activated platelets and microbial stimuli have been associated with more rapid pathways that preserve neutrophil viability (non-lytic NETs)[13].

Because these pathways can generate structurally and compositionally distinct NETs, their antigenic properties may also differ. Although NET formation contributes to host defense, excessive NET production or defective clearance can promote persistent inflammation and autoimmunity. NET accumulation has been implicated in systemic lupus erythematosus[14] and rheumatoid arthritis[15]. NETs are also abundant in inflamed intestinal tissue from patients with UC and may contribute to epithelial-barrier disruption, tissue injury, and thrombo-inflammatory complications[16].

Additionally, NET accumulation and antibody-mediated dysregulation have been reported in antiphospholipid syndrome[17,18], and antibodies that recognize NET-associated structures have been described in several autoimmune and inflammatory diseases, where they have been associated with impaired NET degradation or clearance and with adverse clinical phenotypes[14,19–21]. Several observations suggest that a subset of a-ANCAs in IBD may recognize antigenic structures associated with NETs: a-ANCA-positive sera can bind NET-coated microbeads, with reduced reactivity after DNA degradation[22,23].

Lactoferrin, a neutrophil-derived protein, becomes reactive to certain UC-associated antibodies when complexed with DNA[24], and DNase treatment of ethanol-fixed neutrophils can reduce or abolish atypical ANCA staining[25]. Ethanol fixation may also produce cellular structures that share morphological or antigenic features with extracellular chromatin[26].

Collectively, these findings support, but do not establish, the possibility that conventional a-ANCA reactivity and antibody recognition of authentic NETs represent partially overlapping immune responses. The relationship between these antibody populations remains unclear. Ethanol-fixed neutrophils may expose artificial or redistributed epitopes that are not present on physiologically generated NETs, whereas authentic NETs may contain stimulus-dependent structures that are not reproduced by conventional ANCA substrates. This distinction could help explain the inconsistent clinical associations reported for a-ANCAs in UC, including their proposed relationships with pouchitis, primary sclerosing cholangitis, and disease course[27–29]. A recent review of ANCA testing identified the characterization of atypical ANCA targets and the validation of NET-based substrates as important future directions, while emphasizing that their clinical utility remains unestablished[30]. Whether NET-reactive UC sera define a functionally relevant phenotype associated with altered NET handling and disease burden therefore remains an important unresolved question.

In this study, we investigated whether sera from patients with UC or CD contain antibodies that recognize experimentally generated NET structures and examined the relationship between this NET reactivity and conventional a-ANCA status. We further assessed whether NET-reactive UC sera bound NET-like structures in inflamed colonic tissue and whether pretreatment with these sera was associated with altered macrophage-mediated NET clearance and inflammatory gene expression in vitro. Finally, we explored the association between NET reactivity and clinical disease phenotype in a selected retrospective IBD cohort. We refer to sera displaying this NET-reactive pattern as anti-NET antibody (ANETA)-positive, while recognizing that the assay is exploratory and that antibody-specific causality requires further validation.

## Materials and Methods

### Study population, serum samples, and clinical data

Serum samples were obtained from 86 individuals. The main inflammatory bowel disease (IBD) cohort comprised 61 patients, including 33 with ulcerative colitis (UC) and 28 with Crohn’s disease (CD). Control samples were obtained from eight healthy volunteers and 14 patients with ANCA-associated vasculitis, including seven with cytoplasmic ANCA (c-ANCA) and seven with perinuclear ANCA (p-ANCA). Three additional patients with UC and high-titer atypical ANCA (a-ANCA; 1:640) served as positive controls in selected experiments but were excluded from the main cohort and clinical analyses.

Patients were recruited from the outpatient clinic of the University Medical Center Groningen (UMCG) between 2007 and 2013. UC and CD were diagnosed according to standard clinical, endoscopic, and histological criteria. Exclusion criteria were pregnancy at the time of serum collection, IBD unclassified or indeterminate colitis, and clinically documented infection within four weeks before sampling.

Serum samples were stored at −80°C and used without heat inactivation. All samples underwent identical handling. The cohort was selected according to conventional a-ANCA status to include comparable numbers of a-ANCA-positive and a-ANCA-negative patients within each IBD subgroup. Because the cohort was enriched according to a-ANCA status, the proportions of ANETA-positive samples observed in this cohort were not interpreted as population seroprevalence estimates.

Clinical information was obtained from medical records and included demographic characteristics, age and disease duration at sampling, disease activity, C-reactive protein concentration, extraintestinal manifestations, treatment history and response, colorectal surgery, and postoperative disease activity. Baseline characteristics were compared between ANETA-positive and ANETA-negative patients with UC.

### Definition of an aggressive UC phenotype

An aggressive UC phenotype was defined, based on adapted criteria from previous studies [31–33], as fulfillment of at least two of the following:

- inadequate clinical response to corticosteroids, immunomodulators, or advanced therapies;
- colorectal surgery attributable to medically refractory UC or UC-related complications; and
- extraintestinal manifestations, including primary sclerosing cholangitis, inflammatory arthritis, or uveitis.

This composite endpoint was used as an exploratory measure of cumulative disease burden.

### Conventional ANCA assessment

ANCA status was reassessed according to the standard operating procedures of the UMCG Laboratory of Medical Immunology. Indirect immunofluorescence was performed using ethanol-fixed granulocyte-coated cytoslides. Serum samples were diluted 1:80 and incubated on the cytoslides for 30 minutes at room temperature. After washing with phosphate-buffered saline (PBS), bound IgG was detected using fluorescein isothiocyanate–conjugated goat anti-human IgG. Slides were examined using a Leica TCS SP8 confocal microscope. Staining patterns were classified as cytoplasmic, perinuclear, atypical, or negative according to established criteria.

Antibodies against proteinase 3 (PR3) and myeloperoxidase (MPO) were assessed using validated capture enzyme-linked immunosorbent assays according to the diagnostic procedures of the UMCG Laboratory of Medical Immunology. Bound antibodies were detected using alkaline phosphatase–conjugated anti-human IgG, and optical-density values were evaluated against validated diagnostic thresholds.

Positive and negative controls were included in each diagnostic run. Conventional ANCA testing participated in the Dutch SKML external quality-assurance program for ANCA and anti-glomerular basement membrane antibody testing. Additional quality-control procedures are described in the Supplementary Methods.

### Ethical considerations

The study was approved by the UMCG Institutional Review Board (approval no. 2008/338) and conducted in accordance with the Declaration of Helsinki. All participants provided written informed consent.

### Neutrophil isolation

Peripheral blood was obtained from the eight healthy adult volunteers into EDTA-containing tubes. Neutrophils were isolated by density-gradient centrifugation using Lymphoprep, followed by erythrocyte sedimentation in 3% dextran and hypotonic erythrocyte lysis with water for 28 seconds, as previously described[34].

Purified neutrophils were resuspended at 5×10⁵ cells/mL in serum-free, phenol red–free RPMI 1640. Within each experimental session, all serum conditions being compared were tested using neutrophils from the same healthy donor to minimize donor-related variability.

### Platelet isolation and activation

Platelets were isolated from citrate-anticoagulated blood obtained from the eight healthy volunteers. Prostaglandin I₂ was added to minimize ex vivo platelet activation. Platelet-rich plasma was obtained by centrifugation at 250 × g for 15 minutes. Platelets were washed with HEPES–Tyrode’s buffer and resuspended in RPMI to the volume corresponding to their original blood volume, defined as a 100% platelet suspension by volume, as previously described[35]. Platelet input was standardized volumetrically across experiments.

Platelet suspensions were preincubated with lipopolysaccharide (LPS; serotype O128) at an amount corresponding to 8 pg per neutrophil for 15–20 minutes at room temperature before addition to neutrophil cultures.

### THP-1 culture and macrophage differentiation

THP-1 human monocytic cells (ATCC TIB-202) were maintained in RPMI 1640 supplemented with 10% fetal bovine serum and 1% penicillin–streptomycin at 37°C in 5% CO₂.

Cells were seeded in 24-well plates at 5×10⁵ cells per well in 1 mL of culture medium containing 10 ng/mL PMA. After 48 hours, the PMA-containing medium was removed, cells were washed twice with PBS, and 1 mL of fresh PMA-free culture medium was added. Cells were rested for 24 hours before experimental use, as previously described [36]. The differentiated cells are hereafter referred to as THP-1-derived macrophages.

### Colonic biopsy specimens and tissue immunofluorescence

Frozen inflamed colonic biopsy specimens from three patients with UC were cut into 4-μm sections and fixed with 4% PFA. Sections were blocked using 2% bovine serum albumin and 2% human serum. To reduce the detection of endogenous tissue IgG, sections were incubated overnight with goat anti-human IgG Fab fragments.

After washing, sections were incubated for 30 minutes with patient serum diluted 1:40. The analysis included serum samples from three ANETA-positive and three ANETA-negative patients, each tested on sections from the three independent UC biopsy specimens.

Neutrophil-associated structures were identified using a mouse anti-human neutrophil elastase antibody. Bound patient IgG and neutrophil elastase were detected using species-appropriate Alexa Fluor–conjugated secondary antibodies, and DNA was counterstained with DAPI. Images compared within an experiment were acquired using identical settings.

These experiments assessed the ability of applied serum IgG to bind structures consistent with NETs in inflamed UC tissue.

### Quantitative comparison of ANCA-subtype binding

For comparison of c-ANCA, p-ANCA, and a-ANCA/ANETA binding to NETs, seven independent serum samples were analyzed per group. For each serum sample and condition, at least six fields of view were acquired as z-stacks consisting of four optical sections. Average-intensity z-projections were generated.

Mean fluorescence intensity of the IgG channel was quantified using ImageJ within a fixed gray-value threshold of 20–255. Measurements from all fields were averaged to generate one value per serum sample for each experimental condition. Individual fields of view and optical sections were treated as technical subsamples rather than independent biological observations.

### Generation of NETs

Neutrophils were seeded at 2.5×10⁵ cells per well and stimulated using two previously described protocols [37].

For PMA-induced (lytic) NET formation, neutrophils were incubated with 20 nM phorbol 12-myristate 13-acetate (PMA) for 3 hours at 37°C.

For LPS-activated platelet-induced (non-lytic) NET formation, preactivated platelets were added to neutrophils and cocultured for 45 minutes at 37°C in 5% CO₂.

NET preparations are identified throughout by their inducing stimulus. Previous studies have associated PMA-induced and LPS-activated platelet-induced NET formation with lytic and rapid non-lytic pathways, respectively [13,37,38].

### Immunofluorescence assessment of NET-reactive serum IgG

Experimentally generated NETs were fixed with 4% paraformaldehyde (PFA) and blocked with 2% bovine serum albumin in PBS for 1 hour at room temperature. Four percent PFA was selected after comparison with 0.5% glutaraldehyde and combinations of 4% PFA with 1% or 1.5% glutaraldehyde. Glutaraldehyde-containing conditions produced increased autofluorescence and compromised NET architecture (Supplementary Figure S2).

Fixed NETs were incubated with patient serum diluted 1:80 for 30 minutes at room temperature. After washing, bound IgG was detected using Alexa Fluor 488– or Alexa Fluor 647–conjugated goat anti-human IgG. DNA was counterstained with 4′,6-diamidino-2-phenylindole (DAPI). Coverslips were mounted using VECTASHIELD Vibrance Antifade Mounting Medium, and images were acquired using a Leica TCS SP8 confocal microscope under standardized acquisition settings.

### Classification of NET reactivity

Samples were analyzed in randomized order by two trained observers who were blinded to clinical information. Four to six fields of view were evaluated per sample at 40× magnification. The ANETA cutoff was derived from preliminary serial-dilution experiments with a-ANCA-positive UC sera (n = 5; Figure 2B and C). At the 1:80 screening dilution, these sera produced NET-associated IgG staining covering on average approximately 10% or more of the field on LPS-activated platelet-induced NETs, whereas healthy control serum and no-serum background remained below 1%. Samples with staining comparable to or greater than the reference level (approximately ≥10% of the field area) were classified as anti-NET antibody (ANETA)-positive; samples below this level were classified as ANETA-negative.

Discordant classifications were resolved by consensus. Interobserver agreement was assessed using Cohen’s κ and was 0.93 (95% confidence interval, 0.72–1.00), corresponding to 96.7% concordance. Two discordant cases were resolved by consensus.

For cohort classification, each serum sample was assessed on ethanol-fixed neutrophils, DNase-treated ethanol-fixed neutrophils, and PFA-fixed NETs on the same experimental day.

The NET-reactivity method was used as an exploratory research assay and was not considered a clinically validated diagnostic test.

### DNase and trypsin treatment

To assess whether detectable serum IgG binding depended on DNA or protein components of the substrate, ethanol-fixed neutrophils and PFA-fixed NETs were treated with DNase I at 10 U/mL for 60 minutes at room temperature. In separate experiments, PFA-fixed NETs were treated with 0.00025% trypsin for 30 minutes at room temperature [22,39].

After treatment, samples were washed and incubated with patient serum diluted 1:80. Bound IgG was detected using fluorescently conjugated goat anti-human IgG, and DNA was counterstained with DAPI.

Loss of binding after DNase or trypsin treatment was interpreted as indicating dependence on the integrity of DNA or protein components of the assay substrate, respectively.

### Fixed-cell macrophage-mediated NET-clearance assay

Neutrophils were labeled with 5-chloromethylfluorescein diacetate (CMFDA) and stimulated using LPS-activated platelets. NET preparations were incubated for 30 minutes with serum from nine ANETA-positive or nine ANETA-negative patients with UC. THP-1-derived macrophages were then added and incubated for 16 hours at 37°C in 5% CO₂.

Cells were fixed and stained using an anti-CD68 antibody followed by an Alexa Fluor 568–conjugated secondary antibody. DNA was counterstained with DAPI. Residual CMFDA-positive neutrophil-derived material was quantified using ImageJ.

Measurements from the acquired fields were averaged to generate one value per independent patient serum sample. Patient serum samples, rather than individual fields of view, were treated as the biological observations.

### Real-time NET-uptake assay

The real-time uptake assay included serum samples from nine ANETA-positive and nine ANETA-negative patients with UC. Samples were tested across three independent experimental sessions. Each session included three different ANETA-positive and three different ANETA-negative sera and used freshly isolated neutrophils from a different healthy donor.

NET preparations were labeled with pHrodo for 1 hour at 37°C and subsequently incubated with patient serum for 30 minutes. After washing, THP-1-derived macrophages were added, and fluorescence was monitored using an IncuCyte live-cell imaging system. Serum-free NET preparations served as controls.

Patient serum samples, rather than individual wells, images, or imaging time points, were treated as the biological observations.

### Real-time quantitative PCR

THP-1-derived macrophages were exposed for 12 hours to unstimulated neutrophils, NETs alone, or NETs pretreated with ANETA-positive or ANETA-negative UC serum. Total RNA was extracted using TRIzol, and complementary DNA was synthesized using M-MLV reverse transcriptase and random primers.

RT-qPCR was performed using a StepOnePlus Real-Time PCR System to quantify TNF, CXCL8, and IL6 transcripts. Expression was normalized to 18S ribosomal RNA and calculated using the 2−ΔΔCt method. Primer and probe information is provided in Supplementary Table S3.

Nine ANETA-positive and nine ANETA-negative serum samples were initially included. Final sample sizes were seven samples per group for TNF, eight per group for CXCL8, and nine per group for IL6. Lower sample sizes resulted from failed amplification or contamination identified during technical quality control. Exclusions were applied independently of ANETA classification. Each patient serum sample contributed one biological observation.

These analyses measured inflammatory gene expression rather than secreted cytokine concentrations.

### Image acquisition and analysis

Images were acquired using a Leica TCS SP8 confocal microscope and analyzed using ImageJ. Acquisition and threshold settings were kept constant for samples compared within the same experimental session.

For each patient serum sample, measurements from all acquired fields were averaged to generate one patient-level value. Individual fields of view, optical sections, wells, and imaging time points were treated as technical subsamples and not as independent biological observations.

Depending on the experiment, fluorescence was quantified as mean IgG fluorescence intensity or percentage positive area. The quantitative metric used for each experiment is specified in the corresponding figure legend.

### Statistical analysis

Continuous variables are presented as mean ± standard deviation or median and interquartile range, as appropriate. Categorical variables are reported as counts and percentages. Independent continuous groups were compared using Student’s t test or the Mann–Whitney U test, as appropriate. Categorical variables were compared using the chi-square test or Fisher’s exact test, as appropriate.

For the quantitative comparison of ANCA subtype and DNase treatment, patient-level mean fluorescence intensity values were analyzed using two-way analysis of variance, with ANCA subtype and DNase treatment as factors, followed by Tukey’s multiple-comparisons test. The interaction between ANCA subtype and DNase treatment was also evaluated.

Inflammatory gene-expression data were analyzed using the Kruskal–Wallis test followed by Dunn’s multiple-comparisons procedure. Correlations between variables were assessed using Spearman’s rank correlation coefficient. Interobserver agreement was assessed using Cohen’s κ with a 95% confidence interval.

Clinical outcomes were compared separately between ANETA-positive and ANETA-negative patients and between a-ANCA-positive and a-ANCA-negative patients. Because ANETA-positive and a-ANCA-positive groups overlapped, they were not treated as mutually exclusive categories.

Binary logistic regression was used to examine the association between ANETA status and the aggressive UC phenotype, adjusting for age and disease duration. Model fit was assessed using the Hosmer–Lemeshow test, and explained variance was estimated using Nagelkerke’s R². Odds ratios are reported with 95% confidence intervals. Given the small, selected UC cohort, clinical analyses were considered exploratory.

Patient serum samples were treated as independent biological observations. Fields of view, optical sections, wells, and imaging time points were considered technical subsamples. All tests were two-sided, and P<.05 was considered statistically significant. Statistical analyses were performed using IBM SPSS Statistics version 29 and GraphPad Prism version 10.

## RESULTS

### Atypical ANCA reactivity on ethanol-fixed neutrophils is frequently DNase-sensitive

We first compared the binding patterns of c-ANCA-, p-ANCA-, and a-ANCA-positive sera on PFA- and ethanol-fixed neutrophils, identified using indirect immunofluorescence microscopy[10]. Ethanol-fixed neutrophils showed the expected cytoplasmic pattern for c-ANCA, perinuclear pattern for p-ANCA, and atypical web-like pattern for a-ANCA (Figure 1). c-ANCA and p-ANCA binding remained detectable on PFA-fixed neutrophils, whereas a-ANCA binding was not detected, consistent with the fixation-dependent behavior of atypical ANCAs [8]. Treatment of ethanol-fixed neutrophils with DNase abolished detectable a-ANCA staining. By contrast, c-ANCA and p-ANCA staining remained detectable, although the p-ANCA signal was reduced (Figure 1). This reduction may reflect loss of DNA-associated material and disruption of cellular architecture during DNase treatment and washing. These observations indicate that detectable a-ANCA reactivity was more dependent on intact DNA-containing structures than classical c-ANCA or p-ANCA reactivity [22,24–26]

**Figure 1.**
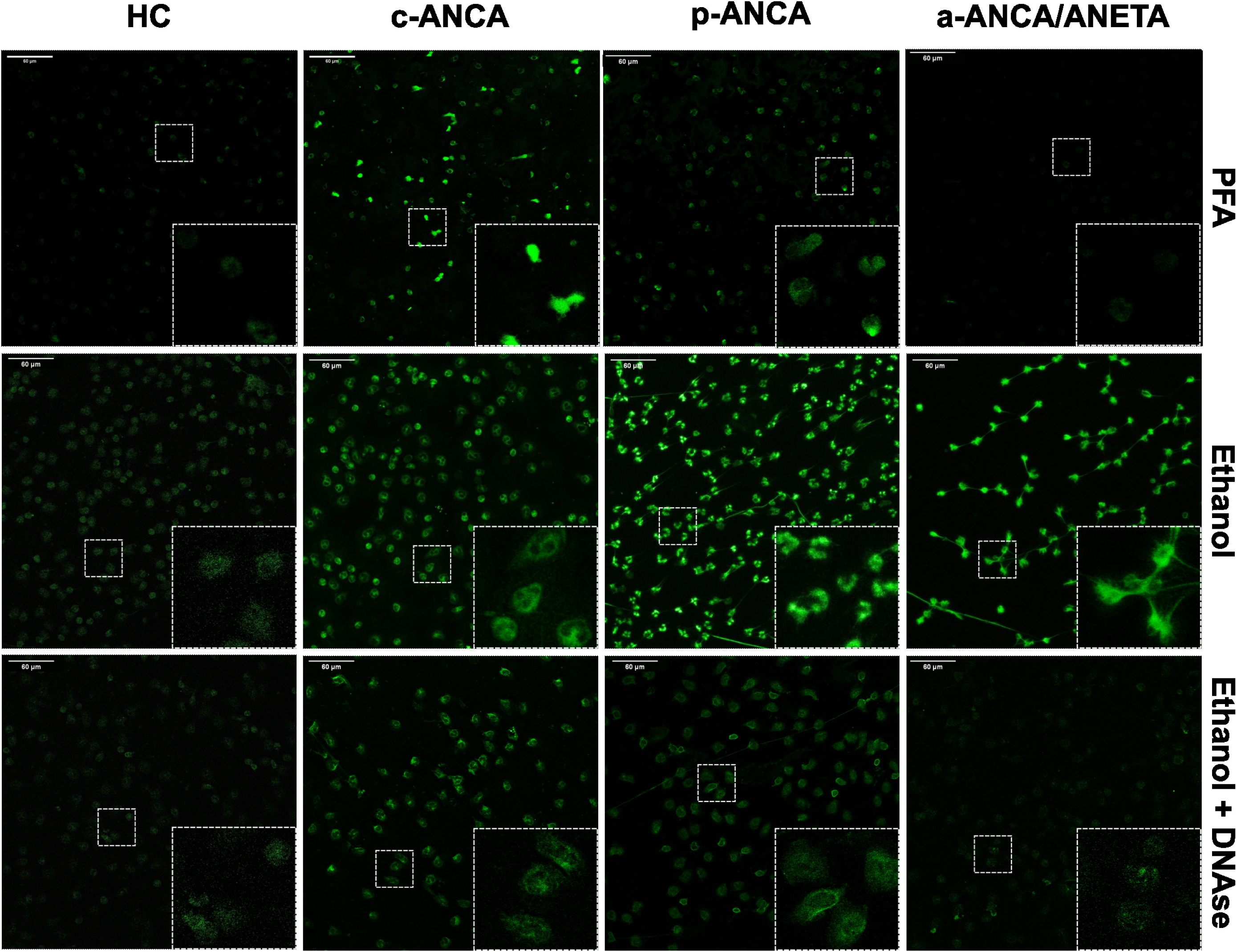
a-ANCA–positive serum binds ethanol-fixed neutrophils in a DNA-dependent manner, but not PFA-fixed neutrophils. Confocal microscopy images show binding of ANCA types (green fluorescence) to neutrophils fixed by PFA, ethanol, and ethanol with DNase. Neutrophils were incubated with control serum, vasculitis patient serum positive for c-ANCA or p-ANCA, or UC patient serum positive for a-ANCA. HC, healthy control serum. Scale bars, 60 µm.

DNase sensitivity was subsequently evaluated among the a-ANCA-positive samples. In the main cohort, binding was lost after DNase treatment in 10 of 14 a-ANCA-positive UC samples (71%) and 12 of 15 a-ANCA-positive CD samples (80%; Supplementary Figure S1). When the three additional high-titer UC controls were included, 13 of 17 UC samples (76%) were DNase-sensitive. These findings indicate variability in DNase sensitivity within the conventional a-ANCA classification.

Samples were independently evaluated by two observers blinded to clinical information. Interobserver agreement was high (Cohen’s κ = 0.93; 95% CI, 0.72–1.00; P<.001), corresponding to 96.7% concordance. Two discordant classifications were resolved by consensus.

### High-titer a-ANCA-positive UC sera show greater reactivity against LPS-activated platelet-induced NETs

We next assessed binding to NETs using sera from five a-ANCA-positive patients with UC. Sera from eight healthy volunteers served as negative controls. NETs were generated using either PMA[13] or LPS-activated platelets[37,40–42].

High-titer a-ANCA-positive UC sera bound both types of NET preparation, but greater IgG signal was observed on LPS-activated platelet-induced NETs (Figure 2A). The signal was concentrated around the residual neutrophil body and along extracellular DNA-containing strands. Binding to PMA-induced NETs was more diffuse and was observed along a smaller proportion of extracellular strands. No comparable binding pattern was detected using healthy-control sera.

**Figure 2.**
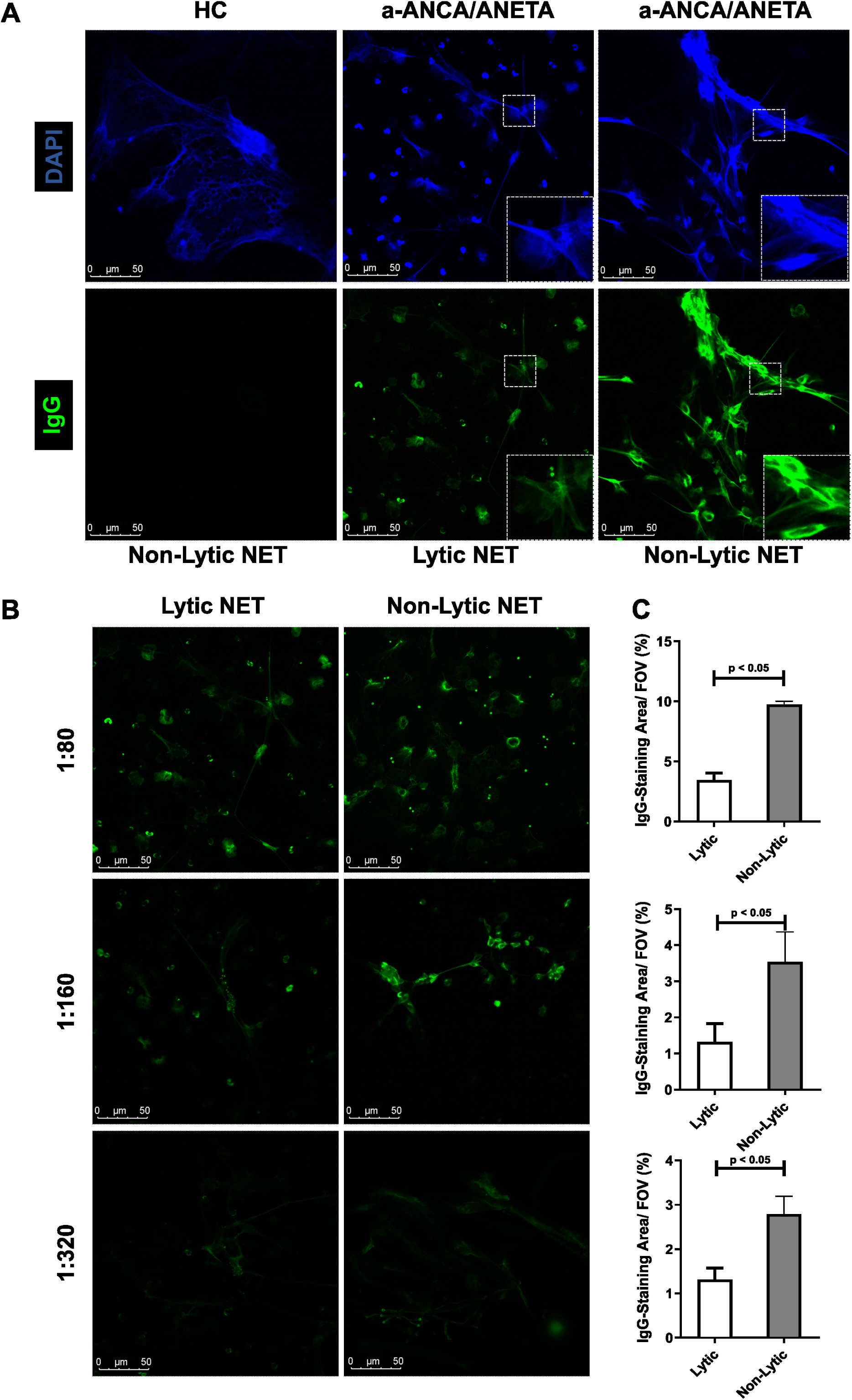
a-ANCA-positive serum shows increased binding reactivity toward non-lytic NETs compared to lytic NETs. (A) Confocal images compare binding of control serum and UC a-ANCA-positive serum to lytic versus non-lytic NETs (induced with PMA and LPS-activated platelets, respectively). Antibody binding (green) and DNA (blue, DAPI) show increased positive signal to non-lytic NETs. (B) Serial dilution assay with a-ANCA-positive serum shows increased binding reactivity to non-lytic NETs that persists at higher dilutions (1:80, 1:160 and 1:320). The lytic-NET IgG image in (A) is the same field shown at 1:80 in (B). (C) Quantitative analysis of IgG-positive areas (percentage per field, n=5 a-ANCA-positive UC sera) using ImageJ confirms increased positive signal to non-lytic NETs at 1:80, 1:160 and 1:320 (top to bottom; mean +/-SD). Scale bars, 50 µm.

Serial-dilution experiments showed greater reactivity against LPS-activated platelet-induced NETs at all dilutions tested (1:80 to 1:320; Figure 2B and C). On the basis of these findings, LPS-activated platelet-induced NETs and a serum dilution of 1:80 were used in subsequent experiments unless otherwise stated; the IgG area of a-ANCA-positive sera at this dilution served as the reference for ANETA classification (see Methods).

### NET reactivity depends on intact DNA and protein components of the assay substrate

We next compared c-ANCA-, p-ANCA-, and a-ANCA-positive serum reactivity against LPS-activated platelet-induced NETs before and after DNase treatment (Figure 3A).

**Figure 3.**
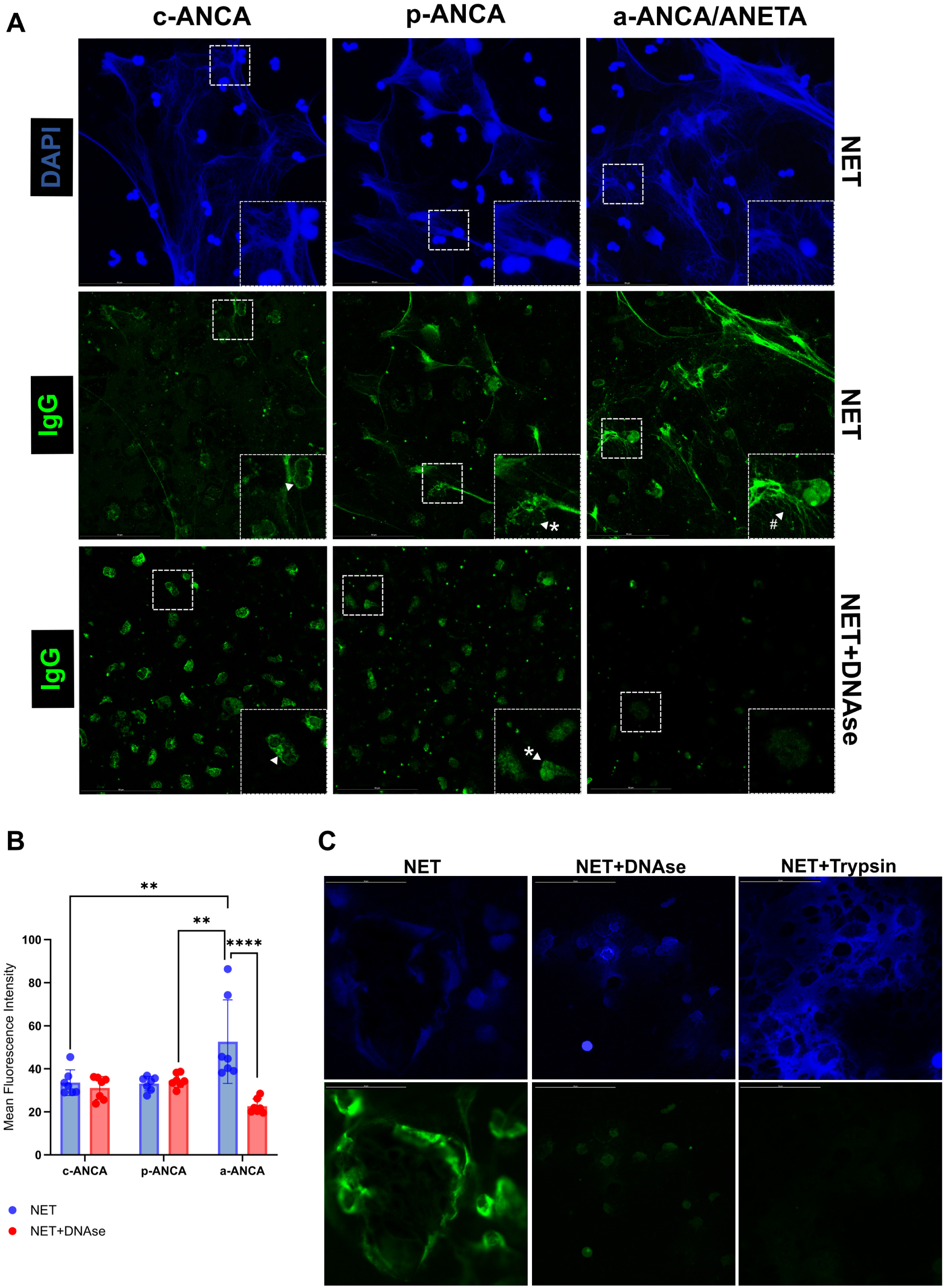
Atypical ANCA binding to NET structures needs intact DNA-protein complexes. (A) Confocal images of c-ANCA, p-ANCA, and a-ANCA/ANETA serum binding on untreated or DNase-treated non-lytic NETs. IgG (green), DNA (DAPI, blue). After DNase treatment, c-ANCA binding remained cytoplasmic, p-ANCA persisted but redistributed, and a-ANCA/ANETA binding was completely abolished. Representative of n=7 serum samples per group. (B) Mean Fluorescence Intensity (IgG, gray value) on non-lytic NETs ± DNase treatment. Each point represents the mean of ≥6 FOVs (average Z-projection, 4 sections) from one independent serum sample. Bars show mean ± SD, n=7 per group. Two-way ANOVA: interaction F(2,36)=13.04, p<0.0001; Tukey post-hoc correction. **p<0.01, ****p<0.0001. (C) a-ANCA/ANETA-positive serum binding to non-lytic NETs is abolished by both DNase and trypsin pre-treatment, confirming requirement for intact DNA-protein complexes. Representative of n=3 independent experiments. See Supplementary Video 1 for 3D reconstruction of localized a-ANCA/ANETA binding.

c-ANCA-positive sera showed relatively limited NET-associated signal, with staining concentrated predominantly in residual cytoplasmic regions. This signal remained detectable after DNase treatment.

p-ANCA-positive sera stained residual neutrophil bodies and extracellular structures. p-ANCA binding persisted after DNase treatment, although its distribution changed (Figure 3A); mean fluorescence intensity was not reduced (Figure 3B).

In contrast, a-ANCA-positive NET-reactive sera showed higher mean IgG fluorescence intensity than c-ANCA- and p-ANCA-positive sera (P=.0037 and P=.0028, respectively; n=7 independent serum samples per group; Figure 3B). DNase treatment abolished detectable NET-associated binding by these sera, whereas c-ANCA and p-ANCA binding remained detectable. Two-way analysis of variance demonstrated an interaction between ANCA subtype and DNase treatment [F(2,36)=13.04;P<.0001], indicating that the effect of DNase differed among ANCA categories.

Treatment of NET preparations with either DNase or trypsin abolished detectable binding by the selected NET-reactive a-ANCA-positive sera (Figure 3C). These findings support dependence of detectable reactivity on the integrity of both DNA and protein components of the NET substrate. Three-dimensional imaging showed that IgG binding was localized to discrete regions of extracellular NET structures rather than being distributed uniformly throughout the DNA scaffold (Supplementary Video 1).

Sera displaying this NET-associated IgG-binding pattern were classified as anti-NET antibody (ANETA)-positive. This exploratory classification identifies NET-reactive serum IgG and does not imply identification of a single molecular antigen or monoclonal antibody population. Throughout, sera are described as ANETA-positive or ANETA-negative; the term ANETA refers to the NET-reactive serum IgG detected by this assay.

### ANETA-positive sera bind NET-like structures in inflamed UC tissue

Neutrophils in colonic tissue are a key diagnostic feature in UC[3,43], and NETs have been detected in inflamed colon tissue from UC patients[44–46]. We next examined whether ANETA-positive UC sera could bind structures consistent with NETs in inflamed colonic tissue. Three ANETA-positive and three ANETA-negative serum samples were each tested on sections from three independent inflamed UC biopsy specimens.

Low-magnification imaging was used to define epithelial and lamina propria compartments and to identify regions for higher-magnification analysis. Compared with ANETA-negative sera, ANETA-positive sera showed increased IgG binding to extracellular DNA-containing structures that colocalized with neutrophil elastase (Figure 4A).

**Figure 4.**
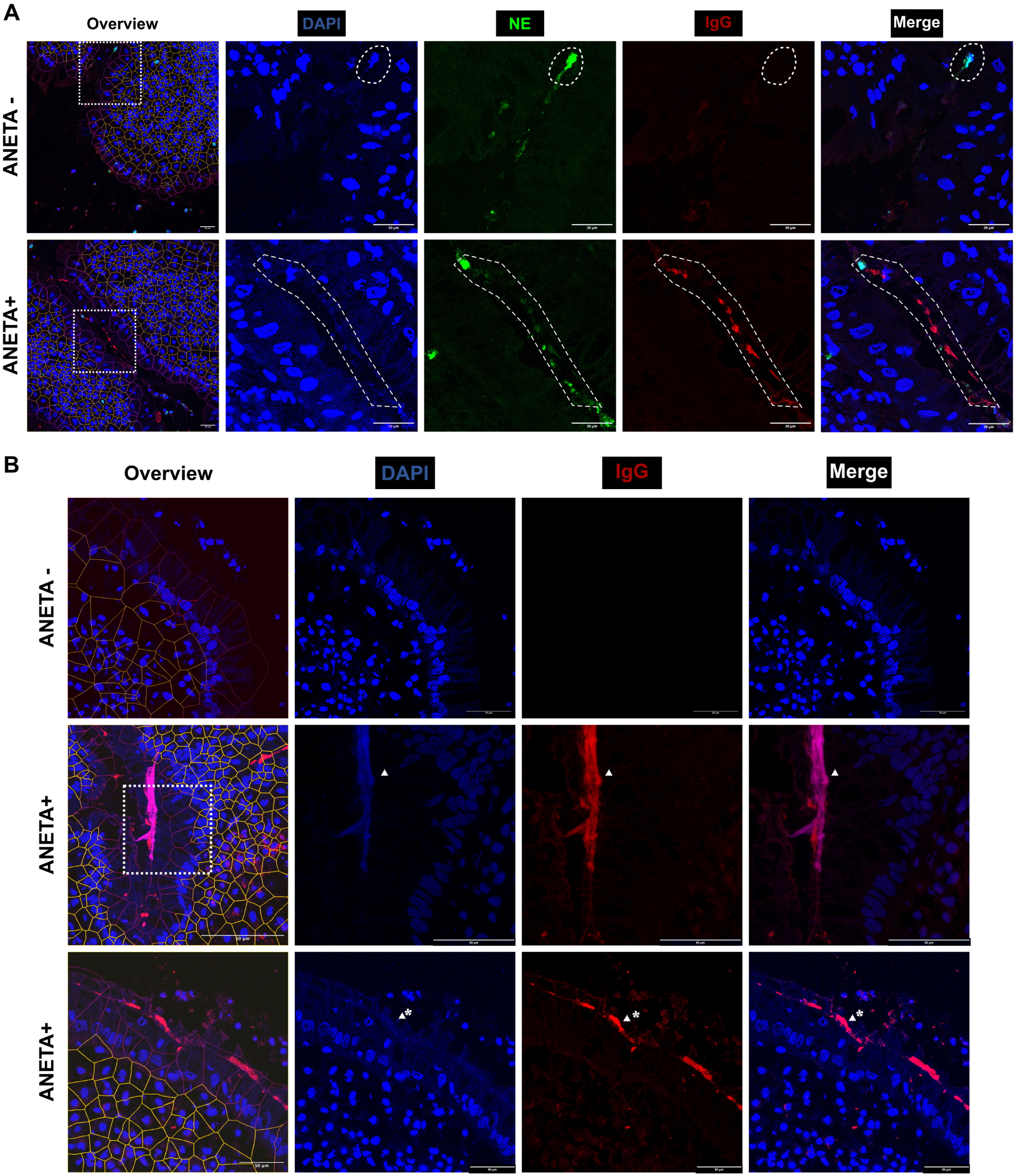
ANETAs recognize NET-like structures in inflamed colon tissues from UC patients. (A) Multi-scale imaging of ANETA binding. Left column (Overview): Low-magnification tissue with epithelium (purple) and lamina propria (yellow) segmentation; white boxes indicate zoom regions. Subsequent columns: High-magnification views of DAPI (DNA/nuclei), NE (neutrophil elastase), IgG (patient serum IgG), and merged channels. Top row: ANETA-negative control. Bottom row: ANETA-positive serum showing increased IgG signal at NET structures (white dashed outlines). Scale bars: 30 µm. (B) Tissue architecture analysis of ANETA-NET localization. Left column (Overview): Epithelium (purple) and lamina propria (yellow) segmentation; white box in middle row indicates zoom region. Subsequent columns: High-magnification DAPI, IgG, and merged images. Top row: ANETA-negative control showing no IgG binding. Middle and bottom rows: ANETA-positive sera showing increased IgG signal at NET structures at mucosal surfaces (white arrowhead) and within cryptitis lesions (asterisk marks crypt abscess). Representative of n=3 ANETA-positive and n=3 ANETA-negative patients. Scale bars: 50 µm.

Binding was observed at the epithelial–lamina propria interface, along mucosal surfaces facing the intestinal lumen, and within regions of cryptitis (Figure 4B). High-resolution imaging demonstrated extracellular web-like structures containing DNA and neutrophil elastase (Supplementary Videos 2 and 3).

These findings indicate that applied ANETA-positive serum IgG can bind structures consistent with NETs in inflamed UC tissue. They do not establish that the applied antibodies were already present within the tissue in vivo, and residual endogenous tissue IgG may contribute to background signal despite Fab-fragment blocking.

### ANETA-positive UC sera are associated with reduced macrophage-mediated clearance of NET-associated material

Previous studies suggest autoantibodies against NETs are linked to reduced NET clearance[17,21,47,48]. We investigated whether ANETA-positive sera affect NET clearance by macrophages[49] in UC. Using the method by Nakazawa et al[50], we labeled neutrophils with CMFDA to generate non-lytic NETs. These NETs were exposed to ANETA-negative and ANETA-positive sera. Macrophages were then applied, and cells were fixed after 16 hours. Residual CMFDA-positive material was markedly reduced after exposure to ANETA-negative serum samples followed by macrophage addition. In contrast, abundant CMFDA-positive material remained when NETs were pre-treated with ANETA-positive serum samples and followed by macrophage exposure (Figure 5A and B). This suggests that ANETA-positive sera reduce macrophage-mediated removal of NET-associated material. The analysis included nine ANETA-positive and nine ANETA-negative sera.

**Figure 5.**
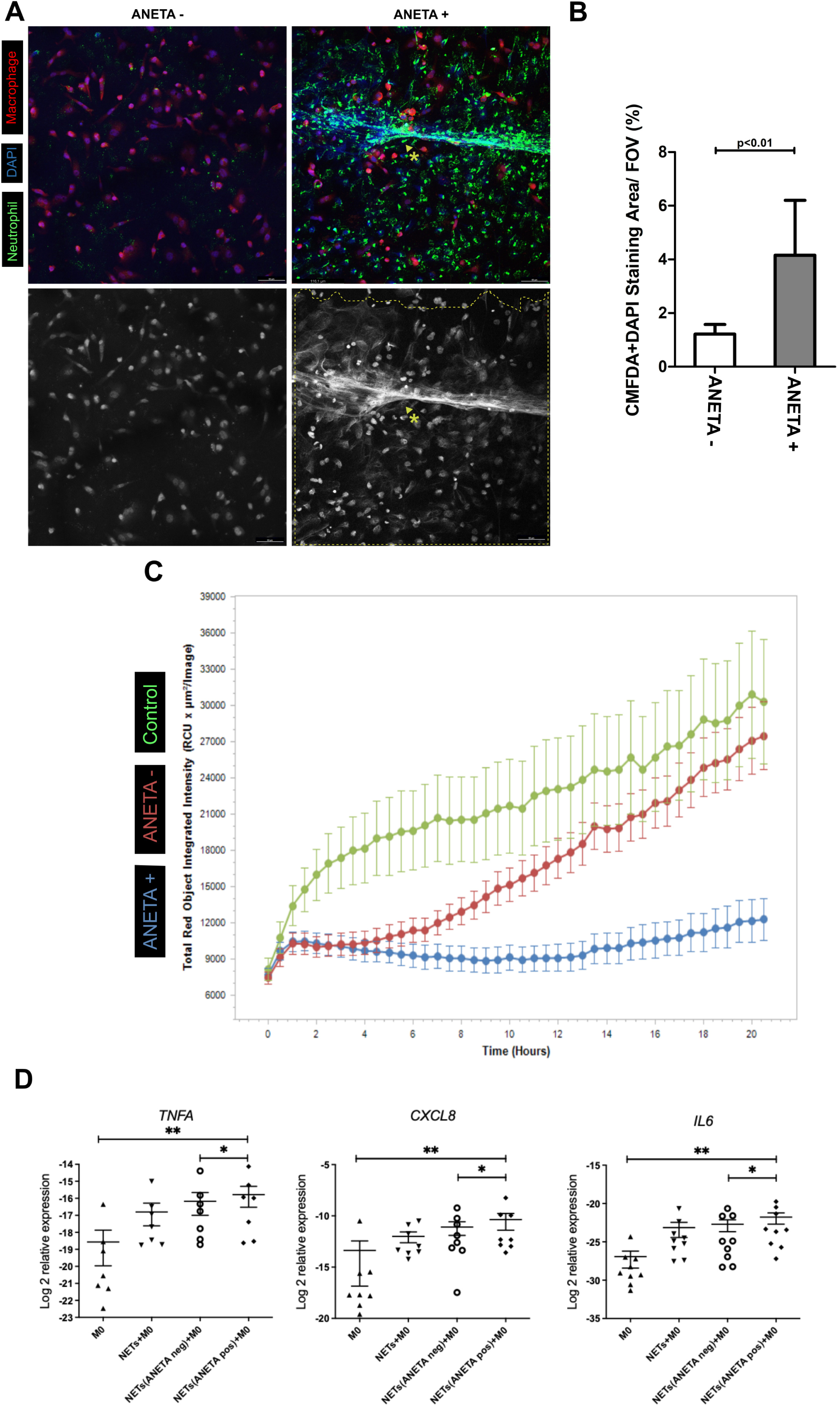
ANETA-positive sera reduce macrophage-mediated NET clearance and are associated with elevated pro-inflammatory cytokine gene expression in vitro. (A) Representative fluorescence microscopy of macrophages (PMA-differentiated THP-1 cells, stained with CD68, red) interacting with non-lytic NETs (CMFDA-labeled neutrophils, green) incubated with ANETA-negative or ANETA-positive serum. Lower panels display thresholded images highlighting NET remnants. Yellow dashed lines and arrowheads indicate NET persistence when ANETAs are present. (B) Quantitative analysis confirms significant inhibition of macrophage-mediated NET clearance (CMFDA/DAPI-positive NET area per field of view, n=5 fields per condition, using n=9 ANETA-positive and n=9 ANETA-negative UC patient sera, each tested independently, representative of three independent experiments). (C) Real-time phagocytosis assay (IncuCyte) using pHrodo fluorescent dye showing time-dependent reduction in NET phagocytosis in ANETA-positive conditions. Representative run from 3 independent experiments (each using 3 different ANETA-positive and 3 different ANETA-negative UC patient sera; n=9 per group in total). Data shown as mean +/- SEM. Control = no serum added. The directional finding was reproduced in all 3 independent experimental sessions. (D) mRNA expression of pro-inflammatory cytokines (TNFA, CXCL8, IL6) in THP-1-derived macrophages after 12h exposure to NETs pre-treated with patient sera. Starting cohort of n=9 ANETA-positive and n=9 ANETA-negative UC patient sera; final per-cytokine sample sizes: TNFA n=7, CXCL8 n=8, IL6 n=9 per group, with lower numbers reflecting technical exclusions during qPCR quality control applied symmetrically and independently of group assignment. Each data point represents one independent patient serum sample. Results expressed as log2 relative expression normalized to 18S rRNA. M0, PMA-differentiated THP-1-derived macrophages. Kruskal–Wallis test with Dunn’s multiple-comparisons test. *P<0.05, **P<0.01.

To examine ANETAs’ effect on NET phagocytosis in real time, we pretreated NETs with pHrodo, a fluorescent dye that is activated during phagocytosis. These NETs were exposed to ANETA-negative (n=9), ANETA-positive sera (n=9), or left untreated as control. Macrophages were then applied to the NETs. NET phagocytosis was reduced in samples treated with ANETA-positive serum, shown by lower red integrated intensity, compared to those treated with ANETA-negative serum or control (Figure 5C and Supplementary Video 4). Each serum was tested independently, with each data point representing one individual patient sample.

To further study the effect of ANETA-mediated impairment of NET clearance on macrophages, we exposed macrophages to neutrophils (control) or non-lytic NETs alone (NETs) or NETs pretreated with ANETA-negative or ANETA-positive serum samples from UC patients. We then measured expression of cytokines TNF-α, CXCL-8, IL-6 in these macrophages (Figure 5D). Using n=9 ANETA-positive and n=9 ANETA-negative UC patient sera as the starting cohort (TNF-α: n=7 per group; CXCL-8: n=8 per group; IL-6: n=9 per group; lower numbers reflect technical exclusions due to failed qPCR reactions or contamination detected during quality control, applied symmetrically and independently of group assignment), each tested independently, expression levels for TNF-α, CXCL-8, and IL-6 were elevated in macrophages exposed to NETs pretreated with ANETA-positive serum compared to those with ANETA-negative serum (Figure 5D).

These findings suggest that ANETA-positive sera may contribute to sustained inflammatory responses by reducing NET clearance and promoting pro-inflammatory macrophage gene expression, though validation in larger independent cohorts remains necessary.

### ANETA positivity is associated with an aggressive disease phenotype in patients with UC

We analyzed archival serum samples with established a-ANCA status from 61 IBD patients collected between 2007 and 2013 (Table 1) for ANETAs to determine if these antibodies always co-exist with a-ANCAs or may be separate entities. Thirty-three UC samples were selected (14 a-ANCA+, 19 a-ANCA-) and 28 CD serum samples (15 a-ANCA+, 13 a-ANCA-). Three serum samples with high a-ANCA/ANETA titers were included as positive controls.

**Table 1.** Demographic and clinical characteristics of patients with IBD.

| **Variables** | All (N=61) |
|---|---|
| **Sex** |  |
| Male, N (%) | 37 (61) |
| Female, N (%) | 24 (39) |
| **Age at the sample was taken, years (mean ± SD)** | 41.3±14.4 |
| **Interval between sampling and the analysis, years (mean ± SD)** | 12.6±2.4 |
| **Disease status at sampling time** |  |
| Active disease, N (%) | 17 (27.9) |
| In remission, N (%) | 44 (72.1) |
| **a-ANCA status (positive%/negative%)** | 29(47.54)/32(52.45) |
| **ANETA status (positive%/negative%)** | 27(44.26)/34(55.73) |
| **Extraintestinal Manifestations, N (%)** |  |
| **Arthralgia** | 27 (44.3) |
| **Primary Sclerosing Cholangitis** | 12 (19.7) |
| **Spondylitis** | 8 (13.1) |
| **CRP, units/µl (mean ± SD)** | 4.9±7.7 |
| **Treatment resistance, N** | 19 |
| Steroids, N (%) | 7 (11.5) |
| Biologics, N (%) | 12 (19.7) |
| **Colorectal surgery, N (%)** | 24 (39.3) |
| **Post-surgery disease activity, N (%)** | 11 (18.0) |

*Values are expressed as number (%), mean ± standard deviation*
*ANETA, serum IgG reactivity against paraformaldehyde-fixed NETs, as defined in Methods; CRP, C-reactive protein*

Samples were tested on ethanol-fixed neutrophils (standard a-ANCA test), ethanol-fixed neutrophils treated with DNase, and PFA-fixed non-lytic NETs (specific for ANETAs; see Methods). Immunofluorescence readouts were performed by two observers unaware of the clinical metadata (including disease severity, treatment resistance, and surgical history). Samples were analyzed in a randomized order for unbiased assessment of staining patterns. To assess the DNase sensitivity of conventional a-ANCA staining, ethanol-fixed neutrophils were also tested after DNase pre-treatment (Table 2, ANCA+DNASE column).

**Table 2.** Serum IgG reactivity on ethanol-fixed neutrophils, DNase-treated ethanol-fixed neutrophils, and paraformaldehyde-fixed NETs in patients with IBD.

| **Serum No.** | **Diagnosis** | **ANCA** | **ANCA+DNASE** | **ANETA** |
|---|---|---|---|---|
| **1** | UC | + | - | + |
| **2** | UC | - | - | + |
| **3** | UC | + | + | + |
| **4** | UC | + | - | + |
| **5** | UC | + | - | + |
| **6** | UC | - | - | + |
| **7** | UC | - | - | + |
| **8** | UC | + | - | + |
| **9** | UC | + | - | + |
| **10** | UC | - | - | + |
| **11** | UC | + | - | + |
| **12** | UC | - | - | + |
| **13** | UC | + | - | + |
| **14** | UC | + | + | + |
| **15** | UC | - | - | + |
| **16** | UC | + | - | + |
| **17** | UC | - | - | + |
| **18** | UC | + | + | + |
| **19** | UC | + | - | + |
| **20** | UC | - | - | - |
| **21** | UC | + | - | - |
| **22** | UC | - | - | - |
| **23** | UC | - | - | - |
| **24** | UC | - | - | - |
| **25** | UC | - | - | - |
| **26** | UC | - | - | - |
| **27** | UC | - | - | - |
| **28** | UC | - | - | - |
| **29** | UC | - | - | - |
| **30** | UC | - | - | - |
| **31** | UC | - | - | - |
| **32** | UC | + | + | - |
| **33** | UC | - | - | - |
| **34** | CROHN | + | - | + |
| **35** | CROHN | + | - | + |
| **36** | CROHN | + | + | + |
| **37** | CROHN | + | - | + |
| **38** | CROHN | + | + | + |
| **39** | CROHN | + | - | + |
| **40** | CROHN | + | - | + |
| **41** | CROHN | - | - | - |
| **42** | CROHN | - | - | - |
| **43** | CROHN | - | - | - |
| **44** | CROHN | - | - | - |
| **45** | CROHN | - | - | - |
| **46** | CROHN | - | - | - |
| **47** | CROHN | + | - | - |
| **48** | CROHN | + | - | - |
| **49** | CROHN | - | - | - |
| **50** | CROHN | + | - | - |
| **51** | CROHN | + | - | - |
| **52** | CROHN | + | - | - |
| **53** | CROHN | + | - | - |
| **54** | CROHN | - | - | - |
| **55** | CROHN | - | - | - |
| **56** | CROHN | - | - | - |
| **57** | CROHN | - | - | - |
| **58** | CROHN | - | - | - |
| **59** | CROHN | - | - | - |
| **60** | CROHN | + | - | - |
| **61** | CROHN | + | + | + |
| **Positive 1** | UC | + | - | + |
| **Positive 2** | UC | + | - | + |
| **Positive 3** | UC | + | - | + |
| **HC 1** | HEALTHY | - | - | - |
| **HC 2** | HEALTHY | - | - | - |
| **HC 3** | HEALTHY | - | - | - |
| **HC 4** | HEALTHY | - | - | - |
| **HC 5** | HEALTHY | - | - | - |
| **HC 6** | HEALTHY | - | - | - |
| **HC 7** | HEALTHY | - | - | - |
| **HC 8** | HEALTHY | - | - | - |

In UC, ANETA and a-ANCA classifications agreed in 24 of 33 patients (73%; Cohen’s κ=0.47; Spearman’s ρ=0.49, P=.004), indicating moderate but incomplete concordance (Figure 6A).

**Figure 6.**
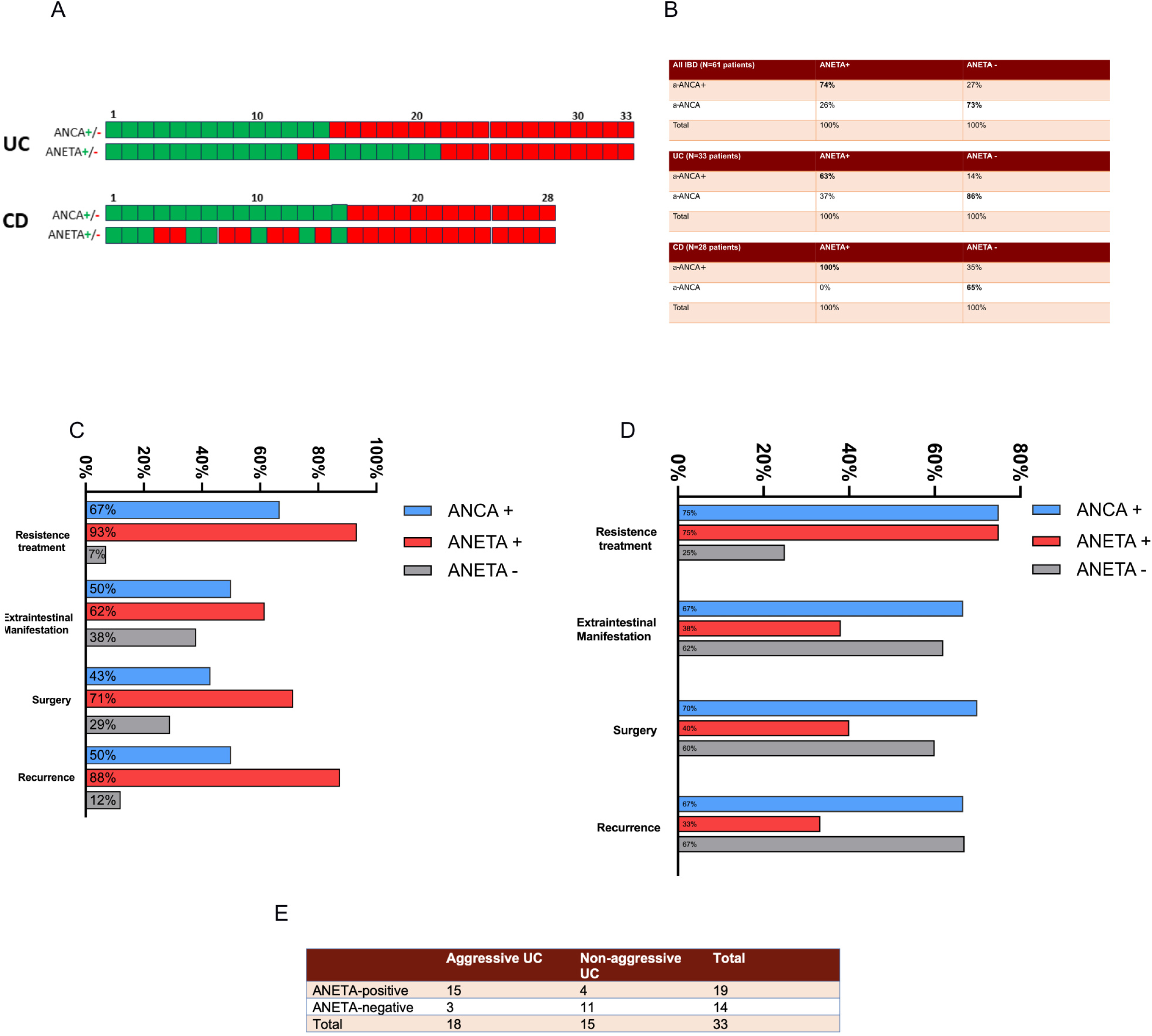
ANETA presence correlates with more severe disease outcomes in UC. (A) Summary graph illustrating concordance and discordance between ANETA and a-ANCA positivity in 33 UC patients (top panel) and 28 CD patients (bottom panel). (B) Detailed table summarizing concordance percentages between ANETA and a-ANCA status (highlighted in bold for clear comparison). (C) Clinical outcomes comparison in UC patients across three serological groups: a-ANCA-positive (blue), ANETA-positive (red), and ANETA-negative (gray). Values represent the percentage of patients with each outcome belonging to each serological group. ANETA-positive patients consistently account for the largest share and ANETA-negative patients the smallest across all four outcomes. Recurrence, post-surgical disease activity; ANCA +, a-ANCA-positive. (D) Corresponding comparison in CD patients. Unlike UC, ANETA-positive CD patients do not account for a consistently larger share of severe outcomes; no formal test of interaction between diagnosis and ANETA status was performed. (E) Cross-tabulation of ANETA status and the aggressive UC phenotype (n=33; aggressive UC in 15/19 ANETA-positive vs 3/14 ANETA-negative patients; Fisher’s exact test P=.002).

Among 33 UC patients, 63% of ANETA-positive samples were also a-ANCA-positive; however, notably, 37% of ANETA-positive samples lacked a-ANCA positivity, highlighting substantial discordance. Additionally, 86% of ANETA-negative UC patients were a-ANCA-negative (Figure 6B). Of all UC patients with treatment resistance, 93% were ANETA-positive compared to 67% ANCA-positive and only 7% ANETA-negative. Similarly, of patients with post-surgical disease activity, 88% were ANETA-positive versus 50% ANCA-positive and 12% ANETA-negative. For colorectal surgery, 71% were ANETA-positive versus 43% ANCA-positive and 29% ANETA-negative. For extraintestinal manifestations, 62% were ANETA-positive versus 50% ANCA-positive and 38% ANETA-negative. Across these outcomes, the largest share of affected patients was ANETA-positive and the smallest ANETA-negative (Figure 6C). Because the cohort was enriched by a-ANCA status and no formal comparison of predictive performance between ANETA and a-ANCA was undertaken, these proportions are descriptive and do not establish the relative predictive value of either marker. In 28 CD patients, all ANETA-positive samples were also a-ANCA-positive, whereas 35% of ANETA-negative CD patients were a-ANCA-positive, indicating a different relationship compared to UC (Figure 6B).

In CD, except for treatment resistance, ANETA-positive patients accounted for a similar or smaller share of severe disease outcomes than a-ANCA-positive and ANETA-negative patients: treatment resistance (75% ANETA+, 75% ANCA+, 25% ANETA-), extraintestinal manifestations (38% ANETA+ vs. 67% ANCA+ vs. 62% ANETA-), colorectal surgery (40% ANETA+ vs. 70% ANCA+ vs. 60% ANETA-), and post-surgical disease activity (33% ANETA+ vs. 67% ANCA+ vs. 67% ANETA-) (Figure 6D). In contrast to UC, apart from treatment resistance, ANETA-negative CD patients accounted for an equal or larger share of severe outcomes than ANETA-positive patients.

Binary logistic regression was performed to assess whether ANETA status was associated with aggressive UC, defined as meeting at least two of the following criteria: (1) insufficient clinical response to standard therapies (including corticosteroids, immunomodulators, or advanced biologics), (2) a history of colorectal surgery due to uncontrolled disease or complications, and (3) the presence of extraintestinal manifestations (e.g., primary sclerosing cholangitis, arthritis, or uveitis) (see Figure 6E). After adjustment for age and disease duration, the model was statistically significant (χ² = 12.96, P = .005; Nagelkerke R² = 0.434; Hosmer-Lemeshow P = .618). Given the number of events relative to the number of covariates, these model-fit statistics should be interpreted with caution.

Aggressive UC was present in 15 of 19 ANETA-positive and 3 of 14 ANETA-negative patients (Fisher’s exact test P=.002; Figure 6E). ANETA positivity remained associated with aggressive UC after adjustment for age and disease duration (OR = 15.9, 95% CI [2.56–99.3], p = 0.003), while age and disease duration were not significant predictors. These findings suggest that ANETA status may warrant evaluation as a biomarker of severe disease phenotype in adequately powered prospective cohorts.

No significant differences in key baseline variables were detected between ANETA-positive and ANETA-negative groups (Table 1, Supplementary Table S4); given the sample size, this does not exclude residual confounding. Given the small sample size and the wide confidence interval, this association should be considered exploratory and hypothesis-generating.

## DISCUSSION

This study describes NET-reactive serum IgG in patients with UC, termed anti-NET antibodies (ANETAs), and examines its functional and clinical associations. ANETA positivity overlapped only partly with conventional a-ANCA status. In vitro, ANETA-positive sera were associated with reduced macrophage-mediated removal of NET-associated material and increased pro-inflammatory gene expression. In the selected retrospective UC cohort, ANETA positivity was associated with an aggressive disease phenotype. Together, these findings suggest that NET reactivity may identify a functionally relevant serological phenotype in UC.

A central question raised by our findings is why a-ANCAs and ANETAs behave differently with respect to fixation. Ethanol fixation permeabilizes neutrophils and redistributes nuclear and cytoplasmic components, exposing structures that are normally concealed, whereas PFA cross-links cellular components largely in place. Atypical ANCAs are typically detected only after ethanol fixation, suggesting that they recognize structures exposed by this rearrangement. ANETAs, in contrast, bound NETs preserved by PFA fixation, showing that their detection does not require ethanol fixation of intact neutrophils (Figure 7A). Enzymatic treatment pointed in the same direction: DNase abolished detectable a-ANCA binding to ethanol-fixed neutrophils in most samples tested, and both DNase and trypsin abolished detectable NET-associated binding by the selected sera tested. Substrate integrity after each treatment was not independently verified, but this pattern is consistent with earlier reports that lactoferrin becomes reactive to certain a-ANCAs only when complexed with DNA[24], that atypical staining is DNase-sensitive[25], and that UC-associated binding to NET-coated beads is directed against complex, DNase-sensitive NET antigens rather than individual granule proteins[22]. Recognition of such composite structures would also help explain why precise a-ANCA targets have been difficult to identify[7].

**Figure 7.**
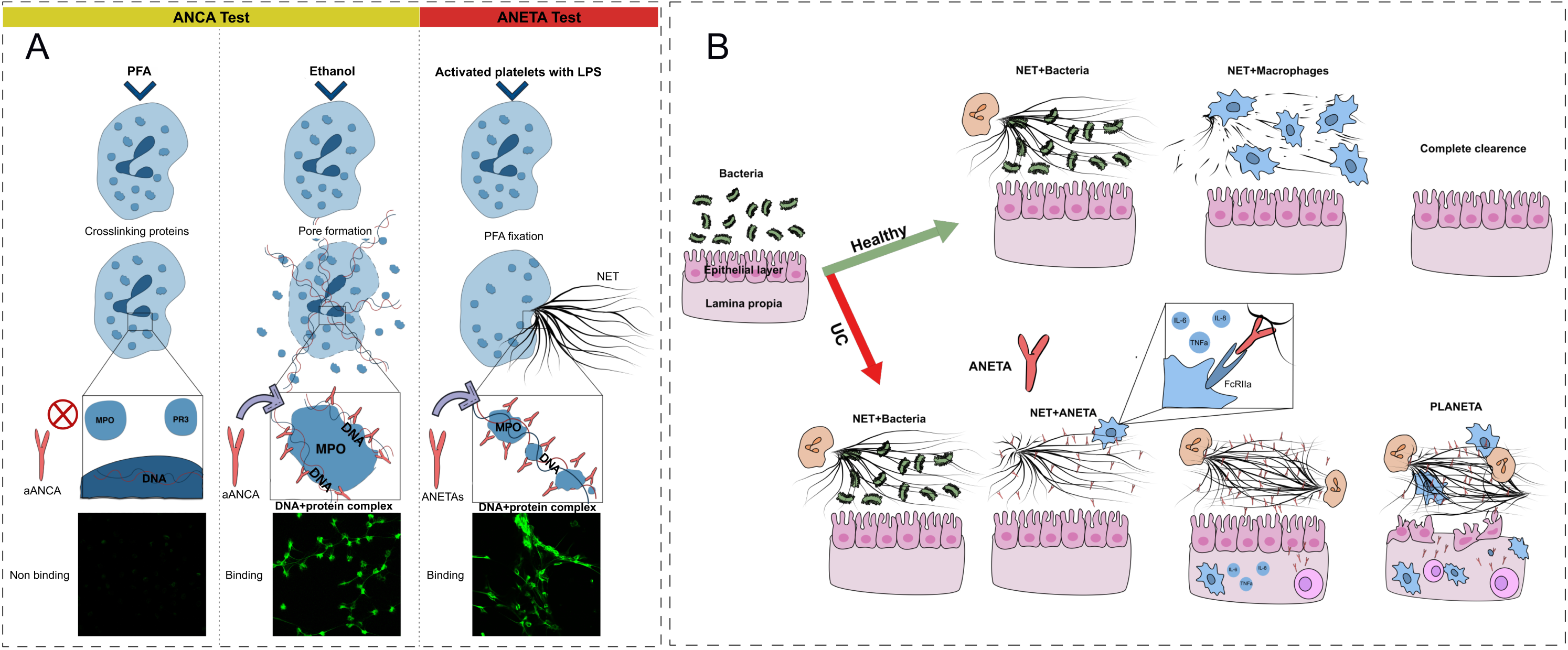
Proposed model of ANETA binding characteristics and the pathogenic inflammatory loop (PLANETAs) in UC. (A) Illustrative schematic and representative immunofluorescence images summarize key findings: Ethanol fixation creates DNA-protein complexes resembling NETs, which may explain a-ANCA binding patterns. Non-lytic NETs induced by LPS-activated platelets contain DNA-protein complexes recognized by ANETAs, whereas PFA fixation of intact neutrophils does not form these complexes, which may explain the differential binding patterns. (B) Hypothetical mechanistic model (PLANETAs) describing how ANETAs could perpetuate chronic UC inflammation: Normally, macrophages clear NETs after inflammation subsides (healthy scenario). ANETAs bound to NETs are proposed to reduce macrophage clearance (hypothesized Fcγ receptor-mediated mechanism, not tested in this study), leading to increased cytokine release (e.g., CXCL8), attracting additional neutrophils, further NET formation, and inflammation (UC pathological scenario).

Differences in substrate architecture offer a plausible explanation for the partial overlap between ANETA and a-ANCA status. a-ANCA testing relies on ethanol-fixed neutrophils, in which nuclear and cytoplasmic components intermix to form structures that may not match those of NETs. Some sera may therefore recognize NET structures that ethanol fixation does not reproduce (ANETA-positive, a-ANCA-negative), whereas others may bind intracellular structures exposed or redistributed by ethanol fixation (a-ANCA-positive, ANETA-negative).

Ethanol-fixed neutrophils have been shown to resemble NETs structurally[26], suggesting that a-ANCAs may in some cases target artificially exposed NET-like structures rather than individual neutrophil antigens. ANETA-positive sera also bound NET-like structures at the apical surface of inflamed UC mucosa, in line with previous reports[16], supporting the tissue relevance of the NET-reactive staining pattern. Because NETs can disrupt the intestinal epithelial barrier[51–54], their presence at this site is relevant to the superficial mucosal inflammation characteristic of UC.

ANETA-positive sera showed greater IgG-positive area on LPS-activated platelet-induced NETs than on PMA-induced NETs. Differences in substrate abundance, protein composition and chromatin architecture between these preparations could contribute to this pattern. During lytic NETosis, neutrophil elastase translocates to the nucleus and processes histones before membrane rupture, and proteomic studies indicate that a substantial proportion of NET-associated autoepitopes can be lost in this process[55–57], whereas non-lytic NETosis proceeds without full cellular lysis[37,38]. Because non-lytic NETosis has been proposed to predominate during inflammation in vivo[13,42], whether the preferential binding reflects recognition of NET structures commonly generated in inflamed tissue remains to be established.

To explore how ANETAs might relate to disease, we assessed macrophage handling of NETs in vitro. NETs pretreated with ANETA-positive sera left more residual NET-associated material after macrophage exposure, generated a lower uptake-associated pHrodo signal, and induced higher TNF, CXCL8 and IL6 transcript levels in macrophages than NETs pretreated with ANETA-negative sera. Because these experiments used whole serum and THP-1-derived macrophages, the effects are attributable to the ANETA-positive serum phenotype rather than formally to IgG, as discussed further below.

Fc receptor engagement is one plausible explanation for these effects. IgG with altered glycosylation patterns has been reported in UC[58–62], which could modulate Fc receptor interactions and macrophage phagocytic activity, and the FCGR2A A519G variant (rs1801274), which affects Fc receptor function, has been associated with UC susceptibility[59,63,64]. Neither was examined here, and this literature provides biological plausibility rather than evidence that the effects we observed are Fc receptor-mediated. On this basis, we propose a working model termed PLANETAs (Proinflammatory Loop induced by ANETAs; Figure 7B). In this model, inflammatory stimuli induce NET formation, and ANETAs bind NET-associated structures. The resulting complexes are proposed to undergo less efficient macrophage clearance and to stimulate inflammatory responses through Fc receptor engagement. This environment could recruit additional neutrophils and sustain NET formation, creating a self-reinforcing inflammatory loop consistent with the chronic, relapsing course of UC. Our observations support investigating this model, but antibody-specific effects, Fc receptor involvement and the downstream feedback loop remain untested.

The clinical relevance of these observations is supported by the association between ANETA positivity and aggressive UC in this cohort. No comparable association was established in CD. Because the cohort was retrospective, single-center and enriched, these associations are hypothesis-generating and do not establish individual predictive value. These associations are nonetheless consistent with meta-analytic evidence that greater NET burden is associated with more severe disease and poorer prognosis in IBD[65]; whether ANETAs contribute to this relationship requires prospective validation.

Several observations support testing this model therapeutically. In experimental colitis, accelerating ANCA clearance by FcRn blockade reduced colonic NET formation and inflammation[66]. Granulocyte and monocyte adsorptive apheresis, which depletes activated granulocytes and monocytes[67,68], has shown clinical benefit in steroid-dependent UC[69]. 5-Aminosalicylic acid[70] and cyclosporine A[71,72] also reduce NET formation in experimental settings. Interventions targeting NET persistence or Fc receptor signaling could help test specific steps of the proposed loop[73].

This work extends earlier observations of NET-directed reactivity in UC sera[22] to authentic NETs, inflamed tissue and macrophage handling of NETs. Further work should define the molecular targets of NET-reactive IgG. Defining these targets may require approaches that preserve native antigenic structures, combined with antibody isolation and structural or proteomic characterization[74–76]. Flow cytometry using NET-coated beads offers a potential route to quantitative, less observer-dependent assessment of NET-reactive serum antibodies[22]. A recent review of ANCA testing likewise identified NET-based substrates as an important direction for atypical ANCA detection, while emphasizing that their analytical and clinical validation is still required[30].

This work addresses a key question in UC immunology, unexplored due to lack of tools and recent NET recognition. Still, some limitations must be noted. Our findings rely on immunofluorescence assays, which introduce subjectivity, although enzymatic controls enhanced specificity. The studied cohort is relatively small and single-center, requiring larger, multi-center validation. Regarding the functional data, the precise mechanisms through which ANETAs inhibit macrophage function were not directly tested; Fc receptor-mediated inhibition of phagocytosis, frustrated phagocytosis due to antibody opsonization of large NET structures, and altered macrophage polarization remain plausible but unconfirmed hypotheses[77–81]. Cytokine responses were quantified by qPCR in macrophages rather than in culture supernatants to avoid confounding by NET-derived cytokines or residual patient sera during co-culture; protein-level validation remains an important next step. The use of ANETA-negative UC patient sera as controls provides an internal control for non-specific serum effects. Baseline variables did not differ significantly between ANETA-positive and ANETA-negative groups (Supplementary Table S4). Future studies using purified ANETAs, Fc receptor blocking antibodies, or primary macrophages from UC patients would allow antibody-specific effects to be tested directly and clarify the pathways involved, building on the whole-serum approach used consistently in published anti-NET antibody studies[14,17–19,48].

In conclusion, our results indicate that sera from a subset of patients with UC contain IgG that recognizes DNA-protein structures within NETs. Unlike classical a-ANCAs, which depend on ethanol fixation of intact neutrophils to expose their targets, ANETAs bind pre-formed extracellular DNA-protein complexes that are already decondensed and accessible in NETs, so fixation-related redistribution is not required for their detection. ANETAs may therefore reflect NET structures formed in inflamed tissue, and their association with impaired macrophage handling of NETs and an aggressive UC phenotype suggests that they could contribute to sustained inflammation. Standardized assays, independent prospective cohorts and purified-antibody studies are needed to establish their clinical utility and to determine whether they act directly.

## Abbreviations

UC: Ulcerative Colitis
IBD: Inflammatory Bowel Disease
NETs: Neutrophil Extracellular Traps
a-ANCAs: Atypical Anti-Neutrophil Cytoplasmic Antibodies
ANETAs: Anti-NET Antibodies
IIF: Immunofluorescence
RT-qPCR: Real-Time Quantitative Polymerase Chain Reaction
PFA: Paraformaldehyde
PMA: Phorbol Myristate Acetate
TLR4: Toll-Like Receptor 4
LPS: Lipopolysaccharides
PR3: Proteinase 3
MPO: Myeloperoxidase
p-ANCAs: types of ANCAs: Cytoplasmic (c-ANCAs) and Perinuclear
FcγRs Fc: Gamma Receptors
TNF-α: Tumor Necrosis Factor Alpha
CXCL-8: Chemokine (C-X-C Motif) Ligand 8
IL-6: Interleukin 6
PLANETAs: Proinflammatory Loop Induced by ANETAs
PBS: Phosphate-Buffered Saline
BSA: Bovine Serum Albumin
CMFDA: 5-Chloromethylfluorescein Diacetate
EDTA: Ethylenediaminetetraacetic Acid
RPMI: Roswell Park Memorial Institute Medium
PGI₂: Prostaglandin I₂
FBS: Fetal Bovine Serum
DAPI: 4’,6-Diamidino-2-Phenylindole
ELISA: Enzyme-Linked Immunosorbent Assay
HEPES: 4-(2-Hydroxyethyl)-1-Piperazineethanesulfonic Acid
IgG: Immunoglobulin G
G-CSF: Granulocyte-Colony Stimulating Factor

## Data availability

All data in our study are available upon request.

## Author contributions

Erick A. Mendieta-Escalante (Conceptualization, Methodology, Writing – original draft, Writing – review & editing)

Daniela Parada-Venegas (Methodology, Investigation, Formal analysis, Data curation) Caroline Roozendaal (Resources, Methodology, Formal analysis, Data curation)

Arno R. Bourgonje (Resources, Methodology, Formal analysis, Data curation) Marcela A. Hermoso (Resources, Methodology, Formal analysis, Data curation)

Klaas Nico Faber (Supervision, Resources, Methodology, Formal analysis, Data curation, Review & Editing)

Gerard Dijkstra (Supervision, Resources, Methodology, Formal analysis, Data curation, Review & Editing)

## References

[1] Kaur A, Goggolidou P. Ulcerative colitis: Understanding its cellular pathology could provide insights into novel therapies. Journal of Inflammation (United Kingdom) 2020;17. 10.1186/s12950-020-00246-4.

[2] Thayer WR, Charland C, Field CE. The Subpopulations of Circulating White Blood Cells in Inflammatory Bowel Disease. Gastroenterology 1976;71:379–84. 10.1016/S0016-5085(76)80439-8.

[3] Geboes K, Riddell R, Öst A, Jensfelt B, Persson T, Löfberg R. A reproducible grading scale for histological assessment of inflammation in ulcerative colitis. Gut 2000;47:404–9. 10.1136/gut.47.3.404.

[4] Hanai H, Takeuchi K, Iida T, Kashiwagi N, Saniabadi AR, Matsushita I, et al. Relationship between fecal calprotectin, intestinal inflammation, and peripheral blood neutrophils in patients with active ulcerative colitis. Dig Dis Sci 2004;49:1438–43. 10.1023/B:DDAS.0000042243.47279.87.

[5] Bennike T, Birkelund S, Stensballe A, Andersen V. Biomarkers in inflammatory bowel diseases: Current status and proteomics identification strategies. World J Gastroenterol 2014;20:3231–44. 10.3748/wjg.v20.i12.3231.

[6] Bossuyt X, Cohen Tervaert JW, Arimura Y, Blockmans D, Flores-Suáez LF, Guillevin L, et al. Revised 2017 international consensus on testing of ANCAs in granulomatosis with polyangiitis and microscopic polyangiitis. Nat Rev Rheumatol 2017;13:683–92. 10.1038/nrrheum.2017.140.

[7] Kyriakidi KS, Tsianos VE, Karvounis E, Christodoulou DK, Katsanos KH, Tsianos E V. Neutrophil anti-neutrophil cytoplasmic autoantibody proteins: Bactericidal increasing protein, lactoferrin, cathepsin, and elastase as serological markers of inflammatory bowel and other diseases. Ann Gastroenterol 2016;29:258–67. 10.20524/aog.2016.0028.

[8] van Beers JJBC, Vanderlocht J, Roozendaal C, Damoiseaux J. Detection of anti-neutrophil cytoplasmic antibodies (ANCA) by indirect immunofluorescence. Methods in Molecular Biology 2019;1901:47–62. 10.1007/978-1-4939-8949-2_4.

[9] Hoffman GS, Specks U. Antineutrophil cytoplasmic antibodies. Arthritis Rheum 1998;41:1521–37. 10.1002/1529-0131(199809)41:9<1521::AID-ART2>3.0.CO;2-A.

[10] Papp M, Altorjay I, Lakos G, Tumpek J, Sipka S, Dinya T, et al. Evaluation of the combined application of ethanol-fixed and formaldehyde-fixed neutrophil substrates for identifying atypical perinuclear antineutrophil cytoplasmic antibodies in inflammatory bowel disease. Clinical and Vaccine Immunology 2009;16:464–70. 10.1128/CVI.00002-09.

[11] Brinkmann V, Reichard U, Goosmann C, Fauler B, Uhlemann Y, Weiss DS, et al. Neutrophil Extracellular Traps Kill Bacteria. Science (1979) 2004;303:1532–5. 10.1126/science.1092385.

[12] Urban CF, Ermert D, Schmid M, Abu-Abed U, Goosmann C, Nacken W, et al. Neutrophil Extracellular Traps Contain Calprotectin, a Cytosolic Protein Complex Involved in Host Defense against Candida albicans. PLoS Pathog 2009;5:e1000639. 10.1371/journal.ppat.1000639.

[13] Yipp BG, Kubes P. NETosis: how vital is it? Blood 2013;122:2784–94. 10.1182/blood-2013-04-457671.

[14] Zhan M, Wang Z, Bao H, Di C, Xia C, Zhang X, et al. Antibodies against neutrophil extracellular traps (NETs) potentiate clinical performance of anti-double-stranded DNA antibodies in systemic lupus erythematosus. Clinical Immunology 2023;249. 10.1016/j.clim.2023.109297.

[15] Apel F, Zychlinsky A, Kenny EF. The role of neutrophil extracellular traps in rheumatic diseases. Nat Rev Rheumatol 2018;14:467–75. 10.1038/s41584-018-0039-z.

[16] Drury B, Hardisty G, Gray RD, Ho G tzer. Neutrophil Extracellular Traps in Inflammatory Bowel Disease: Pathogenic Mechanisms and Clinical Translation. Cmgh 2021;12:321–33. 10.1016/j.jcmgh.2021.03.002.

[17] Zuo Y, Yalavarthi S, Gockman K, Madison JA, Gudjonsson JE, Kahlenberg JM, et al. Anti–Neutrophil Extracellular Trap Antibodies and Impaired Neutrophil Extracellular Trap Degradation in Antiphospholipid Syndrome. Arthritis and Rheumatology 2020;72:2130–5. 10.1002/art.41460.

[18] Zuo Y, Navaz S, Tsodikov A, Kmetova K, Kluge L, Ambati A, et al. Anti–Neutrophil Extracellular Trap Antibodies in Antiphospholipid Antibody–Positive Patients: Results From the Antiphospholipid Syndrome Alliance for Clinical Trials and InternatiOnal Networking Clinical Database and Repository. Arthritis and Rheumatology 2023;75:1407–14. 10.1002/art.42489.

[19] de Bont CM, Stokman MEM, Faas P, Thurlings RM, Boelens WC, Wright HL, et al. Autoantibodies to neutrophil extracellular traps represent a potential serological biomarker in rheumatoid arthritis. J Autoimmun 2020;113. 10.1016/j.jaut.2020.102484.

[20] Mahajan A, Herrmann M, Muñoz LE. Clearance deficiency and cell death pathways: A model for the pathogenesis of SLE. Front Immunol 2016;7. 10.3389/fimmu.2016.00035.

[21] Hakkim A, Fürnrohr BG, Amann K, Laube B, Abed UA, Brinkmann V, et al. Impairment of neutrophil extracellular trap degradation is associated with lupus nephritis. Proceedings of the National Academy of Sciences 2010;107:9813–8. 10.1073/pnas.0909927107.

[22] Roitsch S, Gößwein S, Neurath MF, Leppkes M. Detection by flow cytometry of anti-neutrophil cytoplasmic antibodies in a novel approach based on neutrophil extracellular traps. Autoimmunity 2018;51:288–96. 10.1080/08916934.2018.1527317.

[23] Mendieta-Escalante EA, Faber KN, Dijkstra G. Current and Emerging Autoantibodies in Ulcerative Colitis. Eur J Immunol 2025;55. 10.1002/eji.202451721.

[24] Teegen B, Niemann S, Probst C, Schlumberger W, Stöcker W, Komorowski L. DNA-bound lactoferrin is the major target for antineutrophil perinuclear cytoplasmic antibodies in ulcerative colitis. Ann. N. Y. Acad. Sci., vol. 1173, Blackwell Publishing Inc.; 2009, p. 161–5. 10.1111/j.1749-6632.2009.04752.x.

[25] Vidrich A, Lee J, James E, Cobb L, Targan S. Segregation of pANCA antigenic recognition by DNase treatment of neutrophils: Ulcerative colitis, type 1 autoimmune hepatitis, and primary sclerosing cholangitis. J Clin Immunol 1995;15:293–9. 10.1007/BF01541319.

[26] Panda R, Krieger T, Hopf L, Renné T, Haag F, Röber N, et al. Neutrophil extracellular traps contain selected antigens of anti-neutrophil cytoplasmic antibodies. Front Immunol 2017;8. 10.3389/fimmu.2017.00439.

[27] Høie O, Aamodt G, Vermeire S, Bernklev T, Odes S, Wolters FL, et al. Serological markers are associated with disease course in ulcerative colitis. A study in an unselected population-based cohort followed for 10 years. J Crohns Colitis 2008;2:114–22. 10.1016/j.crohns.2007.10.001.

[28] Fleshner PR, Vasiliauskas EA, Kam LY, Fleshner NE, Gaiennie J, Abreu-Martin MT, et al. High level perinuclear antineutrophil cytoplasmic antibody (pANCA) in ulcerative colitis patients before colectomy predicts the development of chronic pouchitis after ileal pouch-anal anastomosis. Gut 2001;49:671–7. 10.1136/gut.49.5.671.

[29] Folci M, Ramponi G, Solitano V, Brunetta E. Serum ANCA as Disease Biomarkers: Clinical Implications Beyond Vasculitis. Clin Rev Allergy Immunol 2021. 10.1007/s12016-021-08887-w.

[30] Cohen Tervaert JW. Indirect immunofluorescence in ANCA testing: past achievements, current indications, and future perspectives. Expert Rev Clin Immunol 2026;22:1147–62. 10.1080/1744666X.2026.2746692.

[31] Yarur AJ, Strobel SG, Deshpande AR, Abreu MT. Predictors of aggressive inflammatory bowel disease. Gastroenterol Hepatol (N Y) 2011;7:652–9.

[32] Krishnareddy S. When combination therapy isn’t working: Emerging therapies for the management of inflammatory bowel disease. World J Gastroenterol 2014;20:1139. 10.3748/wjg.v20.i5.1139.

[33] Romberg-Camps MJL, Dagnelie PC, Kester ADM, Hesselink-van de Kruijs MAM, Cilissen M, Engels LGJB, et al. Influence of Phenotype at Diagnosis and of Other Potential Prognostic Factors on the Course of Inflammatory Bowel Disease. Am J Gastroenterol 2009;104:371–83. 10.1038/ajg.2008.38.

[34] Hsu AY, Peng Z, Luo H, Loison F. Isolation of human neutrophils from whole blood and buffy coats. Journal of Visualized Experiments 2021;2021. 10.3791/62837.

[35] Wrzyszcz A, Urbaniak J, Sapa A, Woźniak M. An efficient method for isolation of representative and contamination-free population of blood platelets for proteomic studies. Platelets 2017;28:43–53. 10.1080/09537104.2016.1209478.

[36] Olivares-Morales MJ, De La Fuente MK, Dubois-Camacho K, Parada D, Diaz-Jiménez D, Torres-Riquelme A, et al. Glucocorticoids impair phagocytosis and inflammatory response against Crohn’s disease-associated adherent-invasive escherichia coli. Front Immunol 2018;9. 10.3389/fimmu.2018.01026.

[37] Pieterse E, Rother N, Yanginlar C, Hilbrands LB, van der Vlag J. Neutrophils discriminate between lipopolysaccharides of different bacterial sources and selectively release neutrophil extracellular traps. Front Immunol 2016;7. 10.3389/fimmu.2016.00484.

[38] Pilsczek FH, Salina D, Poon KKH, Fahey C, Yipp BG, Sibley CD, et al. A Novel Mechanism of Rapid Nuclear Neutrophil Extracellular Trap Formation in Response to Staphylococcus aureus. The Journal of Immunology 2010;185:7413–25. 10.4049/jimmunol.1000675.

[39] Pires RH, Felix SB, Delcea M. The architecture of neutrophil extracellular traps investigated by atomic force microscopy. Nanoscale 2016;8:14193–202. 10.1039/c6nr03416k.

[40] Liew PX, Kubes P. The Neutrophil’s role during health and disease. Physiol Rev 2019;99:1223–48. 10.1152/physrev.00012.2018.

[41] Clark SR, Ma AC, Tavener SA, McDonald B, Goodarzi Z, Kelly MM, et al. Platelet TLR4 activates neutrophil extracellular traps to ensnare bacteria in septic blood. Nat Med 2007;13:463–9. 10.1038/nm1565.

[42] Yipp BG, Petri B, Salina D, Jenne CN, Scott BNV, Zbytnuik LD, et al. Infection-induced NETosis is a dynamic process involving neutrophil multitasking in vivo. Nat Med 2012;18:1386–93. 10.1038/nm.2847.

[43] Parigi TL, Cannatelli R, Nardone OM, Zammarchi I, Shivaji U, Furfaro F, et al. Neutrophil-only Histological Assessment of Ulcerative Colitis Correlates with Endoscopic Activity and Predicts Long-term Outcomes in a Multicentre Study. J Crohns Colitis 2023. 10.1093/ecco-jcc/jjad110.

[44] Dinallo V, Marafini I, Di Fusco D, Laudisi F, Franzè E, Di Grazia A, et al. Neutrophil Extracellular Traps Sustain Inflammatory Signals in Ulcerative Colitis. J Crohns Colitis 2019. 10.1093/ecco-jcc/jjy215.

[45] Bennike TB, Carlsen TG, Ellingsen T, Bonderup OK, Glerup H, Bøgsted M, et al. Neutrophil Extracellular Traps in Ulcerative Colitis. Inflamm Bowel Dis 2015;21:2052–67. 10.1097/mib.0000000000000460.

[46] Li T, Wang C, Liu Y, Li B, Zhang W, Wang L, et al. Neutrophil Extracellular Traps Induce Intestinal Damage and Thrombotic Tendency in Inflammatory Bowel Disease. J Crohns Colitis 2020;14:240–53. 10.1093/ecco-jcc/jjz132.

[47] Leffler J, Martin M, Gullstrand B, Tydén H, Lood C, Truedsson L, et al. Neutrophil Extracellular Traps That Are Not Degraded in Systemic Lupus Erythematosus Activate Complement Exacerbating the Disease. The Journal of Immunology 2012;188:3522–31. 10.4049/jimmunol.1102404.

[48] Zuo Y, Yalavarthi S, Navaz SA, Hoy CK, Harbaugh A, Gockman K, et al. Autoantibodies stabilize neutrophil extracellular traps in COVID-19. JCI Insight 2021;6. 10.1172/jci.insight.150111.

[49] Farrera C, Fadeel B. Macrophage Clearance of Neutrophil Extracellular Traps Is a Silent Process. The Journal of Immunology 2013;191:2647–56. 10.4049/jimmunol.1300436.

[50] Nakazawa D, Shida H, Kusunoki Y, Miyoshi A, Nishio S, Tomaru U, et al. The responses of macrophages in interaction with neutrophils that undergo NETosis. J Autoimmun 2016;67:19–28. 10.1016/j.jaut.2015.08.018.

[51] Sun S, Duan Z, Wang X, Chu C, Yang C, Chen F, et al. Neutrophil extracellular traps impair intestinal barrier functions in sepsis by regulating TLR9-mediated endoplasmic reticulum stress pathway. Cell Death Dis 2021;12:606. 10.1038/s41419-021-03896-1.

[52] Lin EYH, Lai HJ, Cheng YK, Leong KQ, Cheng LC, Chou YC, et al. Neutrophil extracellular traps impair intestinal barrier function during experimental colitis. Biomedicines 2020;8. 10.3390/BIOMEDICINES8080275.

[53] Floyd JL, Prasad R, Dupont MD, Adu-Rutledge Y, Anshumali S, Paul S, et al. Intestinal neutrophil extracellular traps promote gut barrier damage exacerbating endotoxaemia, systemic inflammation and progression of diabetic retinopathy in type 2 diabetes. Diabetologia 2025;68:866–89. 10.1007/s00125-024-06349-4.

[54] Lai H-J, Doan HT, Lin EY, Chiu Y-L, Cheng Y-K, Lin Y-H, et al. Histones of Neutrophil Extracellular Traps Directly Disrupt the Permeability and Integrity of the Intestinal Epithelial Barrier. Inflamm Bowel Dis 2023;29:783–97. 10.1093/ibd/izac256.

[55] Papayannopoulos V, Metzler KD, Hakkim A, Zychlinsky A. Neutrophil elastase and myeloperoxidase regulate the formation of neutrophil extracellular traps. Journal of Cell Biology 2010;191:677–91. 10.1083/jcb.201006052.

[56] de Bont CM, Eerden N, Boelens WC, Pruijn GJM. Neutrophil proteases degrade autoepitopes of NET-associated proteins. Clin Exp Immunol 2019;199:1–8. 10.1111/cei.13392.

[57] Petretto A, Bruschi M, Pratesi F, Croia C, Candiano G, Ghiggeri G, et al. Neutrophil extracellular traps (NET) induced by different stimuli: A comparative proteomic analysis. PLoS One 2019;14. 10.1371/journal.pone.0218946.

[58] Castro-Dopico T, Dennison TW, Ferdinand JR, Mathews RJ, Fleming A, Clift D, et al. Anti-commensal IgG Drives Intestinal Inflammation and Type 17 Immunity in Ulcerative Colitis. Immunity 2019;50:1099–1114.e10. 10.1016/j.immuni.2019.02.006.

[59] Castro-Dopico T, Clatworthy MR. IgG and Fcγ receptors in intestinal immunity and inflammation. Front Immunol 2019;10. 10.3389/fimmu.2019.00805.

[60] Lin R, Chen H, Shu W, Sun M, Fang L, Shi Y, et al. Clinical significance of soluble immunoglobulins A and G and their coated bacteria in feces of patients with inflammatory bowel disease. J Transl Med 2018;16. 10.1186/s12967-018-1723-0.

[61] Šimurina M, de Haan N, Vučković F, Kennedy NA, Štambuk J, Falck D, et al. Glycosylation of Immunoglobulin G Associates With Clinical Features of Inflammatory Bowel Diseases. Gastroenterology 2018;154:1320–1333.e10. 10.1053/j.gastro.2018.01.002.

[62] Trbojević Akmačić I, Ventham NT, Theodoratou E, Vučković F, Kennedy NA, Krištić J, et al. Inflammatory Bowel Disease Associates with Proinflammatory Potential of the Immunoglobulin G Glycome. Inflamm Bowel Dis 2015:1. 10.1097/MIB.0000000000000372.

[63] Jostins L, Ripke S, Weersma RK, Duerr RH, McGovern DP, Hui KY, et al. Host-microbe interactions have shaped the genetic architecture of inflammatory bowel disease. Nature 2012;491:119–24. 10.1038/nature11582.

[64] Castro-Dopico T, Colombel JF, Mehandru S. Targeting B cells for inflammatory bowel disease treatment: back to the future. Curr Opin Pharmacol 2020;55:90–8. 10.1016/j.coph.2020.10.002.

[65] Wu Y-J, Huang Y, Fang H, Gu B-Y, Ge H-C, Xu R-Y, et al. Neutrophil extracellular traps as a potential therapeutic target in inflammatory bowel disease: a systematic review and meta-analysis. Front Immunol 2026;17. 10.3389/fimmu.2026.1935261.

[66] Wen C, Hu H, Yang W, Zhao Y, Zheng L, Jiang X, et al. Targeted inhibition of FcRn reduces NET formation to ameliorate experimental ulcerative colitis by accelerating ANCA clearance. Int Immunopharmacol 2022;113. 10.1016/j.intimp.2022.109474.

[67] Saniabadi AR. Treating inflammatory bowel disease by adsorptive leucocytapheresis: A desire to treat without drugs. World J Gastroenterol 2014;20:9699. 10.3748/wjg.v20.i29.9699.

[68] Hanai H, Takeda Y, Eberhardson M, Gruber R, Saniabadi AR, Winqvist O, et al. The mode of actions of the Adacolumn therapeutic leucocytapheresis in patients with inflammatory bowel disease: a concise review. Clin Exp Immunol 2010;163:50–8. 10.1111/j.1365-2249.2010.04279.x.

[69] Imperiali G, Amato A, Terpin MM, Beverina I, Bortoli A, Devani M, et al. Granulocyte-Monocyte Apheresis in Steroid-Dependent, Azathioprine-Intolerant/Resistant Moderate Ulcerative Colitis: A Prospective Multicenter Study. Gastroenterol Res Pract 2017;2017:1–5. 10.1155/2017/9728324.

[70] Kirchner T, Hermann E, Möller S, Klinger M, Solbach W, Laskay T, et al. Flavonoids and 5-aminosalicylic acid inhibit the formation of neutrophil extracellular traps. Mediators Inflamm 2013;2013. 10.1155/2013/710239.

[71] Flores C, Fouquet G, Moura IC, Maciel TT, Hermine O. Lessons to Learn From Low-Dose Cyclosporin-A: A New Approach for Unexpected Clinical Applications. Front Immunol 2019;10. 10.3389/fimmu.2019.00588.

[72] Xu C, Ye Z, Jiang W, Wang S, Zhang H. Cyclosporine A alleviates colitis by inhibiting the formation of neutrophil extracellular traps via the regulating pentose phosphate pathway. Molecular Medicine 2023;29:169. 10.1186/s10020-023-00758-8.

[73] Long D, Mao C, Xu Y, Zhu Y. The emerging role of neutrophil extracellular traps in ulcerative colitis. Front Immunol 2024;15:1–17. 10.3389/fimmu.2024.1425251.

[74] Talucci I, Maric HM. Epitope landscape in autoimmune neurological disease and beyond. Trends Pharmacol Sci 2024;45:768–80. 10.1016/j.tips.2024.07.007.

[75] Toride King M, Brooks CL. Epitope mapping of antibody-antigen interactions with X-ray crystallography. Methods in Molecular Biology 2018;1785:13–27. 10.1007/978-1-4939-7841-0_2.

[76] Gomes DEB, Yang B, Vanella R, Nash MA, Bernardi RC. Integrating Dynamic Network Analysis with AI for Enhanced Epitope Prediction in PD-L1:Affibody Interactions. J Am Chem Soc 2024;146:23842–53. 10.1021/jacs.4c05869.

[77] Baranov M V., Kumar M, Sacanna S, Thutupalli S, van den Bogaart G. Modulation of Immune Responses by Particle Size and Shape. Front Immunol 2021;11. 10.3389/fimmu.2020.607945.

[78] Prashar A, Bhatia S, Gigliozzi D, Martin T, Duncan C, Guyard C, et al. Filamentous morphology of bacteria delays the timing of phagosome morphogenesis in macrophages. Journal of Cell Biology 2013;203:1081–97. 10.1083/jcb.201304095.

[79] Qi YT, Zhang FL, Tian SY, Wu HQ, Zhao Y, Zhang XW, et al. Nanosensor detection of reactive oxygen and nitrogen species leakage in frustrated phagocytosis of nanofibres. Nat Nanotechnol 2024;19:524–33. 10.1038/s41565-023-01575-0.

[80] Smith KGC, Clatworthy MR. FcγRIIB in autoimmunity and infection: evolutionary and therapeutic implications. Nat Rev Immunol 2010;10:328–43. 10.1038/nri2762.

[81] Anania JC, Chenoweth AM, Wines BD, Hogarth PM. The Human FcγRII (CD32) Family of Leukocyte FcR in Health and Disease. Front Immunol 2019;10. 10.3389/fimmu.2019.00464.

