## Supplementary_data for "NET-Reactive Antibodies in Ulcerative Colitis Relate to Atypical ANCA, NET Clearance, and Disease Severity"

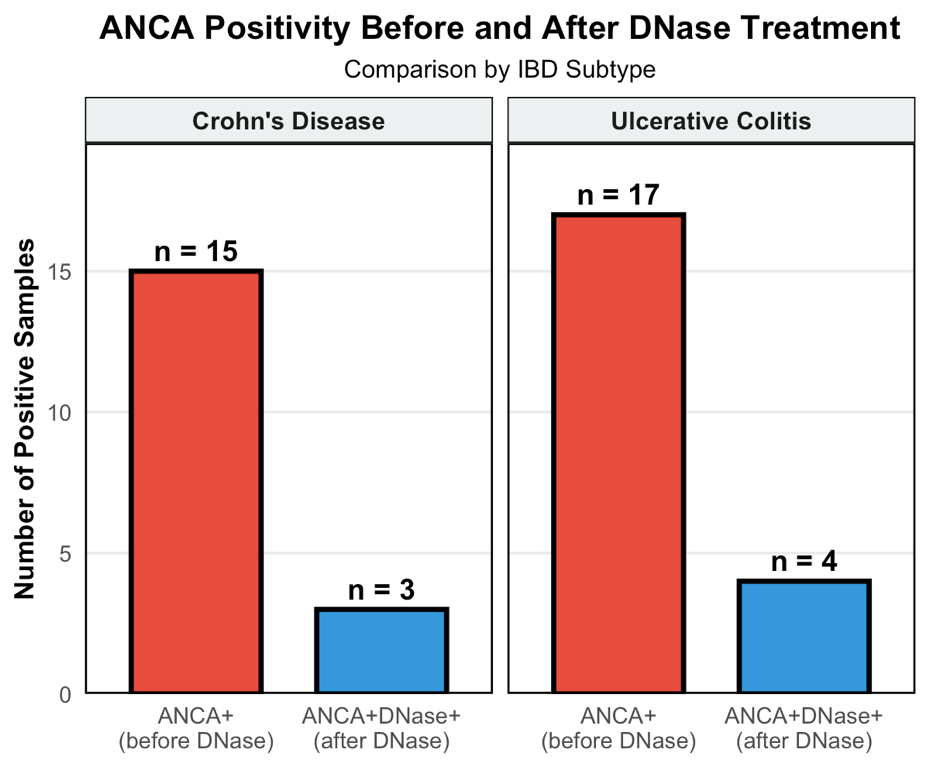

***Supplementary Figure S1. Validation of DNase-dependent ANCA binding patterns across the a-ANCA-positive cohort.*** *ANCA binding was assessed on ethanol-fixed neutrophils before and after DNase treatment. Red bars indicate the number of a-ANCA-positive samples before DNase treatment. Blue bars indicate samples that retained binding after DNase treatment (DNase-resistant). The decrease from red to blue demonstrates that the majority of a-ANCA-positive samples are DNase-sensitive, losing binding after DNA degradation, consistent with targeting DNA-protein complexes. Crohn's Disease: 15 a-ANCA+ patients; 12/15 (80%) lost binding after DNase (DNase-sensitive), while 3/15 (20%) retained binding (DNase-resistant). Ulcerative Colitis: 17 a-ANCA+ samples (14 from main cohort + 3 high-titer positive controls [1:640]); 13/17 (76%) lost binding after DNase (DNase-sensitive), while 4/17 (24%) retained binding (DNase-resistant). Within the main cohort alone, 10/14 (71%) were DNase-sensitive and 4/14 (29%) were DNase-resistant.*

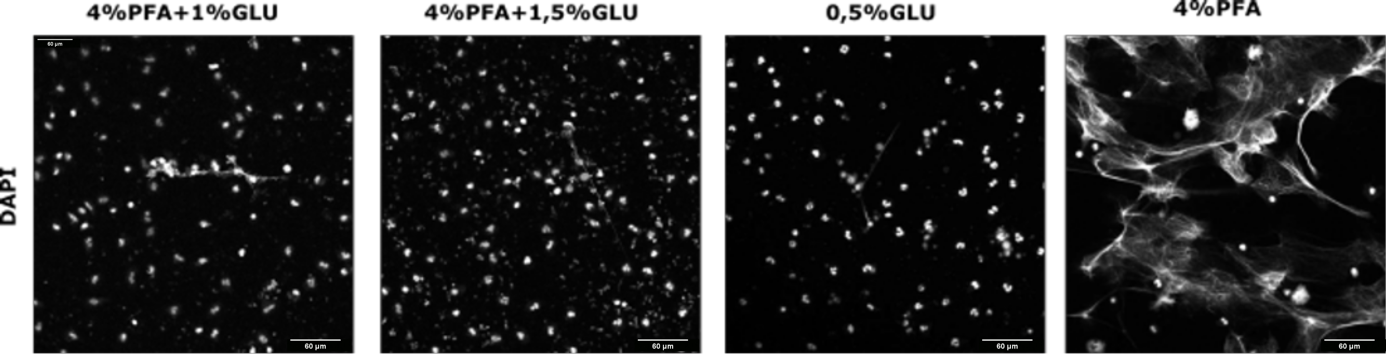

***Supplementary Figure S2. Evaluation of fixation methods for the ANETA assay.*** *NETs induced by LPS-activated platelets were fixed with (left to right) 4% PFA + 1% glutaraldehyde, 4% PFA + 1.5% glutaraldehyde, 0.5% glutaraldehyde, or 4% PFA alone, and stained with DAPI. Fixation with glutaraldehyde alone or in combination with PFA resulted in loss of NET structural integrity, with predominantly nuclei remaining, and increased autofluorescent background. 4% PFA alone showed minimal autofluorescence and optimal preservation of NET web-like architecture, supporting its selection as the standard fixative for ANETA detection. Scale bars = 60 μm.*

**Table S1. Reagents used in this study**

| **Reagent** | **Company** | **Catalog Number** |
| --- | --- | --- |
| Phosphate-buffered saline (PBS) | Thermo Fisher Scientific (Waltham, MA, USA) | 11593377 |
| Bovine Serum Albumin (BSA), 2% | Capricorn Scientific (Ebsdorfergrund, Hesse, Germany) | BSA-1S |
| Lymphoprep | StemCell Technologies (Vancouver, BC, Canada) | 07851 |
| Ethylenediaminetetraacetic acid solution (EDTA) | Sigma-Aldrich (St. Louis, MO, USA) | 03690-100 |
| Prostaglandin I2 (PGI2) | Cayman Chemical (Ann Arbor, MI, USA) | 61849-14-7 |
| HEPES-Tyrode’s solution | Sigma-Aldrich (St. Louis, MO, USA) | H3375 |
| RPMI 1640 Medium, no phenol red | Thermo Fisher Scientific (Waltham, MA, USA) | 11835030 |
| Fetal Bovine Serum (FBS) | Thermo Fisher Scientific (Waltham, MA, USA) | A5256701 |
| Penicillin/Streptomycin | Thermo Fisher Scientific (Waltham, MA, USA) | 15140122 |
| Phorbol 12-myristate 13-acetate (PMA) | Sigma-Aldrich (St. Louis, MO, USA) | P1585 |
| Lipopolysaccharide (LPS) O128 | Sigma-Aldrich (St. Louis, MO, USA) | L2755 |
| RNase-Free DNase | Promega (Madison, WI, USA) | M6101 |
| Trypsin | Invitrogen (Carlsbad, CA, USA) | 15400-054 |
| Paraformaldehyde (PFA), 4% | Sigma-Aldrich (St. Louis, MO, USA) | 1.04003.1000 |
| DAPI | Sigma-Aldrich (St. Louis, MO, USA) | 10236276001 |
| CMFDA | Invitrogen (Carlsbad, CA, USA) | C7025 |
| pHrodo Dye | Sartorius (Göttingen, Lower Saxony, Germany) | 4649 |
| TRIzol | Invitrogen (Carlsbad, CA, USA) | 15596018 |
| M-MLV Reverse Transcriptase | Invitrogen (Carlsbad, CA, USA) | 28025-013 |
| RNase OUT | Invitrogen (Carlsbad, CA, USA) | 10777019 |
| QPCR Master Mix plus-dTTP | Eurogentec (Liège, Belgium) | RT-QP2X-03+WOUN |
| TaqMan Gene Expression Assay Hs00372324_m1 | Applied Biosystems (Foster City, CA, USA) | 4331182 |

**Table S2. Antibodies used in this study**

| **Antibody** | **Company** | **Catalog Number** |
| --- | --- | --- |
| AffiniPure Fab Fragment Goat Anti-Human IgG | Jackson ImmunoResearch (West Grove, PA, USA) | 109 007 003 |
| Alexa Fluor-488 Goat Anti-Mouse IgG | Invitrogen (Carlsbad, CA, USA) | A11029 |
| FITC Goat Anti-Human IgG | Sigma-Aldrich (St. Louis, MO, USA) | F9512-1ml |
| Alexa Fluor-647 Goat Anti-Human IgG | Thermo Fisher Scientific (Waltham, MA, USA) | A-21445 |
| Mouse anti-human neutrophil elastase | Dako (Glostrup, Denmark) | M075201-2 |

**Table S3. mRNA primer sequences used in this study**

| **Gene** | **Primer Sequence (Forward)** | **Primer Sequence (Reverse)** |
| --- | --- | --- |
| CXCL8 (IL-8) | CTTGGCAGCCTTCCTGATTT | TTGGAGTATGTCTTTATGCACTGACA |
| 18S rRNA | CGGCTACCACATCCAAGGA | CCAATTACAGGGCCTCGAAA |
| TNFA (TNF-α) | CCCTGGTATGAGCCCATCTATC | AAAGTAGACCTGCCCAGACTCG |
| IL6 | TGGCTGAAAAAGATGGATGCT | CAAACTCCAAAAGACCAGTGATGA |

**Supplementary Methods: Quality Control and Assay Validation Procedures**

**Internal Quality Control**

For each immunofluorescence assay, a set of internal controls was included: a positive control for c-ANCA, a positive control for p-ANCA, a negative serum control, and a PBS control. Patient results were considered valid only if all controls showed the expected staining patterns and titers. If control results were abnormal (e.g., unexpected fluorescence or titer), the run was reviewed with a medical immunologist and, if necessary, repeated or rejected. All decisions were documented in the laboratory quality control records. Additionally, a trend analysis of all internal control results was conducted every three months to ensure continued consistency and reliability.

**External Quality Assurance**

The laboratory’s ANCA diagnostics are externally validated by regular participation in the national SKML (Stichting Kwaliteitsbewaking Medische Laboratoriumdiagnostiek) external quality assurance program (ANCA-GBM). Anti-elastase determinations are cross-validated through inter-laboratory exchanges with Erasmus MC Rotterdam. This ensures that our assay results are consistent with national and international laboratory standards.

**Performance Characteristics and Sample Quality**

The performance of our immunoassays, including accuracy and precision, is continuously monitored and has been retrospectively validated according to institutional protocols (KLIMVAL-13 and MIVAL-062). Potentially interfering factors, such as hemolytic, icteric, lipemic, or bacterially contaminated sera, were noted and considered during result interpretation. Samples with visible particulates or clots were centrifuged prior to analysis; any abnormal findings were reported and annotated in the results.

**Table S4. Baseline characteristics and potential confounders in ulcerative colitis (UC) patients by ANETA status**

| Variable | ANETA-Negative (n = 14) | ANETA-Positive (n = 19) | p-value |
| --- | --- | --- | --- |
| Age, years (mean ± SD) | 47.2 ± 11.5 | 44.4 ± 14.3 | 0.790 |
| BMI (mean ± SD) | 28.9 ± 8.6 | 24.9 ± 3.9 | 0.068 |
| Disease duration, years | 14.3 ± 11.2 | 10.9 ± 9.0 | 0.254 |
| Sex, female (%) | 8 (57%) | 9 (47%) | 0.688 |

Legend: Values represent mean ± SD for continuous variables and n (%) for categorical variables. p-values from Mann-Whitney U (continuous) or Pearson chi-square test (sex). ANETA = Anti-NET antibody.

**Supplementary Video Legends**

**Supplementary Video 1.** Three-dimensional reconstruction of confocal z-stacks showing IgG from an ANETA-positive UC serum (green) bound to discrete regions of LPS-activated platelet-induced NETs (DNA, DAPI, blue).

**Supplementary Video 2.** High-resolution confocal imaging of inflamed UC colonic tissue showing extracellular web-like structures containing DNA (DAPI, blue) and neutrophil elastase (green).

**Supplementary Video 3.** High-resolution confocal imaging of a second region of inflamed UC colonic tissue showing extracellular web-like structures containing DNA (DAPI, blue) and neutrophil elastase (green).

**Supplementary Video 4.** Real-time IncuCyte imaging of pHrodo-labeled LPS-activated platelet-induced NETs pretreated with ANETA-negative or ANETA-positive UC serum and exposed to THP-1-derived macrophages; red fluorescence indicates phagocytic uptake.
